# Interplay between co-resident prophages shapes prophage replication programs and promotes host genome reorganization

**DOI:** 10.64898/2026.12.29.777263

**Authors:** Sokrich Ponndara, Nicolas Delhaye, Jakub Czarnecki, Stéphanie Bury-Moné, Romain Koszul, Axel Cournac, Nara Figueroa-Bossi, Frédéric Boccard, Lionello Bossi, Virginia Lioy

**Affiliations:** Université Paris-Saclay, CEA, CNRS, Institute for Integrative Biology of the Cell (I2BC), 91198, Gif-sur-Yvette, France; Institut Pasteur, Université Paris Cité, CNRS UMR 3525, Unité Plasticité du Génome Bactérien, Département Génomes et Génétique, Paris, France; Finnish Institute for Health and Welfare (THL), Helsinki, Finland; Department of Genomes and Genetics, Spatial Regulation of Genomes Unit, Institute Pasteur, Université Paris Cité, CNRS UMR 3525, Paris, France

## Abstract

Bacterial genomes frequently harbor multiple bacteriophages integrated in their chromosomes. These prophages are major drivers of bacterial evolution as they can carry genes that improve bacterial fitness and adaptation to hosts and environments. Upon stress, prophages can be induced to enter the lytic cycle; however, the extent to which co-resident prophages cooperate or compete during this process remains poorly understood. Here, we investigated the concomitant activation of the Gifsy-1 and Gifsy-3 prophages in *Salmonella enterica* serovar Typhimurium by inducing expression of their shared antirepressor, AntG, independently of DNA damage. Using genomics, fluorescence microscopy and flow cytometry, we examined the replication programs of these prophages and uncovered a competitive interaction between them. While Gifsy-3 actively regulates the replication program and abundance of Gifsy-1, the two prophages also affect each other’s excision dynamics. Hi-C analyses revealed that prophage induction elicits extensive changes in *Salmonella* chromosome architecture, accompanied by physical interactions between the chromosome and the replicating prophage DNA. Altogether, our findings uncover a competitive cross-talk between co-resident prophages that balances lytic development and impacts bacterial chromosome organization during induction.

## Introduction

Bacteria and phages have coexisted for hundreds of millions of years, evolving traits that facilitate either peaceful coexistence or a fierce arms race (1, 2). Despite an array of bacterial defenses against phage infection, phages often manage to circumvent them, leading either to the killing of the bacterial host or to a parasitic relationship with it. The latter outcome, known as lysogeny, most often involves the integration of phage DNA into the bacterial chromosome. Lysogeny can persist through countless cell divisions as the prophage silences the genes necessary for viral development via a transcriptional repressor. The prophage becomes a permanent component of the bacterial genome and can express functions beneficial to the host, such as virulence factors in pathogenic bacteria or factors involved in DNA protection during oxidative damage (1, 3–6) or defense systems that protect the lysogenic bacterium against infection by other phages (7–11).

The coexistence of bacterial and phage DNA in a lysogen comes to an end when the bacterium experiences genotoxic stress, which triggers prophage induction. During this process, the phage genome is excised, replicated and packaged in viral particles that are released through lysis of the host cell. The released phage can spread and infect susceptible bacteria. If it establishes lysogeny, incorporation of its genome into the host chromosome can provide an evolutionary advantage in a “quantum leap” (12). Prophage induction is typically triggered by DNA-damaging conditions that activate the RecA protein and the SOS response. Two major pathways have been described: the classical Lambda phage pathway, in which RecA stimulates the autoproteolytic cleavage of the phage repressor, leading to the expression of phage genes required for the lytic cycle (13), and an alternative pathway in which RecA-mediated cleavage of the SOS repressor LexA leads to the synthesis of a prophage-encoded antirepressor that binds to and inactivates the phage repressor (14). In both cases, upon induction, the phage DNA proceeds through the excision–replication–packaging (ERP) pathway (6). Notably, some lambdoid phages delay excision and replicate bidirectionally while still integrated into the host genome, leading to a phenomenon termed “escape replication” (15–17). Escape replication has been observed in several prophages (18, 19), including the prophage Fels-1 in *S.* Typhimurium strain LT2, upon exposure to DNA damage by peroxide (20). Interestingly, deletion of the *xis*/*int* genes of the *Salmonella* Gifsy-1 prophage triggers escape replication upon induction (20), supporting the idea that such a phenomenon might be associated with a delay in excision. It is postulated that escape replication might be beneficial for phage production, evolution and spreading of virulence factors (18). For instance, in the pathogenic *E. coli* O157 Sakai strain lysogenic for 18 functional and cryptic prophages, escape replication was observed upon exposure to Mitomycin C for several such elements (18). Additionally, this study revealed that some viral particles presented recombinant genomes, suggesting that recombinational exchanges occur at high frequency during prophage induction in poly-lysogenic strains.

Bacterial chromosomes are more than just a large piece of DNA: they are highly organized in a multiscale manner by multiple factors such as Nucleoid Associated Proteins (NAPs), Structural Maintenance of Chromosomes (SMC) complexes and molecular crowding, and by various processes (e.g., replication, transcription, segregation) (21, 22). Extensive research has focused on understanding how these factors and processes are integrated and orchestrated in vivo to create the precise genome organization framework that enables bacterial cells to execute their genetic programs (21, 22). Moreover, genome organization and content are directly linked to the ability of bacteria to thrive in specific conditions (*i.e.,* lifestyles) and to manage interactions with other organisms, whether beneficial or detrimental (23–26). How prophage activation and phage infection (27) impact bacterial genome organization is an open question and constitutes an emerging area of interest. Recently, a 12-strain community of enteric non-pathogenic bacteria, established in the mouse gut several years ago, was analysed using proximity ligation-based DNA sequencing techniques (Hi-C) (28). This analysis revealed that some prophages (14 out of 44 candidates) display a distinctive topological signature that is preserved over time. This signature consists of domains appearing as squares in Hi-C contact maps, with prominent dots at their corners (hereafter “corner peaks”). These features have been proposed to arise from phage genome circularization, although the molecular mechanisms underlying the formation of these prophage-induced domains remain unknown. Remarkably, in that study, spontaneous prophage induction did not significantly alter the overall 3D organization of the chromosome (28).

When several prophages coexist within the same bacterial strain, they face a common challenge upon induction: each must complete its development and produce infectious particles before the host cell lyses. This creates a strong selective pressure for prophages to evolve mechanisms that promote their own successful development at the expense of competing prophages. *Salmonella enterica* model strain ATCC14028s is an example of such a polylysogenic environment. This strain harbors four prophages, three of which, Gifsy-1, Gifsy-2, and Gifsy-3, follow the antirepressor pathway of induction (Figure 1A-1B). Interestingly, Gifsy-1 and Gifsy-3 encode 100% identical antirepressors (AntG), despite significant differences in their respective repressor sequences and DNA-binding specificities (14). Recently, it was shown that Gifsy-1 encodes a prophage competition element (CPE), RemAIN, that curbs the development of co-resident prophages. The *remAIN* locus encodes a tRNA-cleaving enzyme (RemN) along with two proteins, RemA and RemI, that regulate its activity. Activated under inducing conditions, RemN cleaves the anticodons of several tRNAs, leading to inhibition of translation that is highly deleterious for the development of ST64B and, to a lesser extent, Gifsy-2 (29). The authors were unable to test the interaction between RemAIN and Gifsy-3 because the induction of Gifsy-1 and Gifsy-3 is intertwined through their shared AntG antirepressor. Subsequent studies revealed that both Gifsy-1 and Gifsy-3 encode additional anti-phage systems. However, these systems target phages infecting from outside, while resident prophages are immune to them (11, 30).

**Figure 1.**
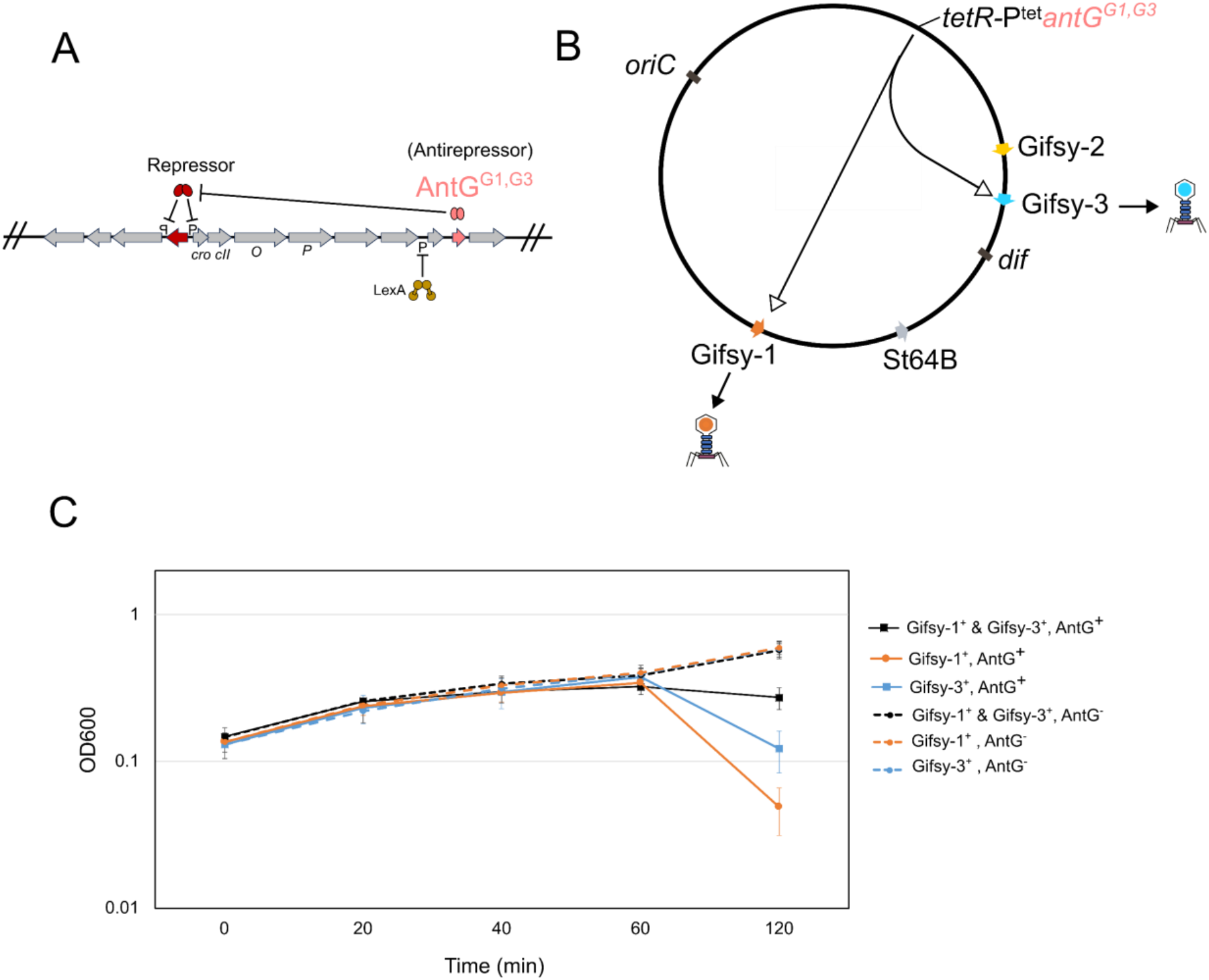
AntG-Mediated Induction and Growth Dynamics of Gifsy-1 and Gifsy-3 Prophages. A) Schematic representation of the genetic region encoding the *antG* gene (antirepressor) in Gifsy prophages. The repressor (red) prevents the transcription of the lytic genes, while the expression of antG is controlled by LexA. Upon DNA damage, AntG is produced and able to interact with the repressor and allow the expression of Gifsy lytic genes, leading to prophage activation. B) *Salmonella* chromosome highlighting the positions of Gifsy-1, Gifsy-2, Gifsy-3 and St64B prophages, as well as the origin of chromosome replication (oriC) and the *dif* site. In this strain, the *antG* of Gifsy-1 and Gifsy-3 is under the control of the Tet promoter (*Ptet*). In the presence of anhydrotetracycline, the *antG* gene is expressed, triggering the lytic cycle of Gifsy-1 and Gifsy-3. C) Growth curves (OD_600_) of *Salmonella* strains carrying Gifsy-1 and/or Gifsy-3 prophages, with or without AntG induction. Strains: Gifsy-1+ & Gifsy-3+ (black), Gifsy-1+ (orange), Gifsy-3+ (blue). Solid lines represent conditions in which *antG* was induced (‘AntG^+^’), while dashed lines represent conditions in which *antG* was not induced (‘AntG^-^’). Error bars indicate standard deviation of three independent replicates.

In the present study, we have taken advantage of the particular regulatory architecture of Gifsy-1 and Gifsy-3, combined with the intertwining of their induction responses, to design a system in which competition between these two prophages could be studied in the absence of any genotoxic stress. In a strain engineered to carry a copy of the *antG* antirepressor gene at an ectopic chromosomal position under the control of *a tetR*-*P_tet_* module, treatment with the *P_tet_* promoter inducer anhydrotetracycline (AHTc), triggers the concomitant induction of both Gifsy-1 and Gifsy-3 prophages in the absence of DNA damage. Our results show that Gifsy-1 and Gifsy-3 strongly compete during induction. Monitoring prophage replication after activation revealed that Gifsy-3 controls the replication program of Gifsy-1 by limiting *in situ* replication and reducing its copy number. Hi-C analysis revealed marked changes in *Salmonella* chromosome folding during activation, accompanied by phage-phage and phage-host contacts and an excision-associated Hi-C signature that reflects a recombinational synapse. In the presence of both prophages, the delayed appearance of these excision-associated signatures was accompanied by delayed host cell lysis, providing more time for Gifsy-3 development. Altogether, this work unveils a competitive cross-talk between two bacteriophages that have evolved a common repressor system ensuring the production of both phages and promoting prophage co-existence within the same host.

## Results

### Gifsy-1 and Gifsy-3 show different replication cycles upon induction

We first characterized the phenotypic consequences of prophage activation in exponentially growing *S.* Typhimurium cells by following their growth and morphology at different time points after induction (Figure 1A-C, Supplementary Figure 1). Induction was achieved by adding anhydrotetracycline (AHTc) to trigger expression of *antG*, which encodes the antirepressor that activates the lytic cycle of Gifsy-1 and Gifsy-3 (Figure 1A-B). Monitoring the optical density during the first two hours after induction revealed that concomitant activation of Gifsy-3 and Gifsy-1 had a bacteriostatic effect on bacterial growth (Figure 1C). We next examined whether prophage induction affected cell morphology and nucleoid organization. *Salmonella* cells were stained with Hoechst 33258 before induction (0 min) and at different times. Following prophage activation, cells became progressively more elongated, particularly after 20, 40 and 60 min (Supplementary Figure 1B). At 40 and 60 min, the nucleoids also displayed a marked change in morphology: they appeared less compact and tended to occupy most of the cell volume (Supplementary Figure 1A). Thus, prophage induction was accompanied by changes in cell size and nucleoid organization, consistent with an alteration of the normal cell cycle (Figure 1C and Supplementary Figure 1).

To follow the replication of the phage and host genomes upon induction, we used Marker Frequency Analysis (MFA). MFA is based on genomic DNA extraction followed by deep sequencing (Hulke et al., 2020). This technique is frequently used to study prophage activation (18, 20, 31, 32) and allows the determination of the relative copy number of loci along the genome. Under non-induced conditions, replication of the bacterial chromosome starts at the origin of replication (*oriC*) and proceeds bidirectionally. Consequently, we observed a higher number of loci around the origin and a lower copy number towards the terminus *(ter)* region in non-induced cells (Figure 2A, 0-min time point and Supplementary Figure 2A). Strikingly, upon prophage induction, MFA revealed changes in the replication pattern of the *Salmonella* chromosome as early as 10 min after induction. At this time point, Gifsy-3 escape replication was already evident with amplification of Gifsy-3 and its flanking regions. At 20 min post-induction, Gifsy-3 escape replication had extended about 145 kb towards the *ter* sites and 110 kb towards *oriC*. In contrast, Gifsy-1, although activated, showed only minor regional amplification at these early time points (Figure 2A, 10- and 20-min time points). At later timepoints (40 and 60 min) both Gifsy-3 and Gifsy-1 appeared to be excised and replicated, as indicated by their increased copy number relative to the flanking chromosomal regions and by an increased *attP/attB* ratio (Figure 2F and Supplementary Table 1). At these time points, replication of the host chromosome and pSLT virulence plasmid were no longer apparent, resulting in a flat MFA profile in these regions (Figure 2A, 40- and 60-min time points). Concerning prophages, the amplification profile of the region flanking Gifsy-3 was asymmetric, particularly at 40 and 60 min post-induction. At 60 min post-induction, the region surrounding Gifsy-3 showed a decline that ended abruptly near position 1,812 kb, at a *ter* site (33). In the opposite direction (*oriC*), a biphasic decline in locus copy number was observed. Interestingly, several genes in the chromosomal region corresponding to the biphasic decline are transcribed in the direction opposite to the inferred direction of Gifsy-3 escape replication, raising the possibility that head-on replication–transcription conflicts contribute to the decline (33, 34). At 40 and 60 min, Gifsy-1 replication appeared to occur without amplification of its flanking regions. Instead, it was associated with a decrease in the copy number of loci towards Gifsy-3, with an abrupt stop at the same *ter* site (∼1,812 kb). This potentially reflects collisions between opposing replication forks at this site.

**Figure 2.**
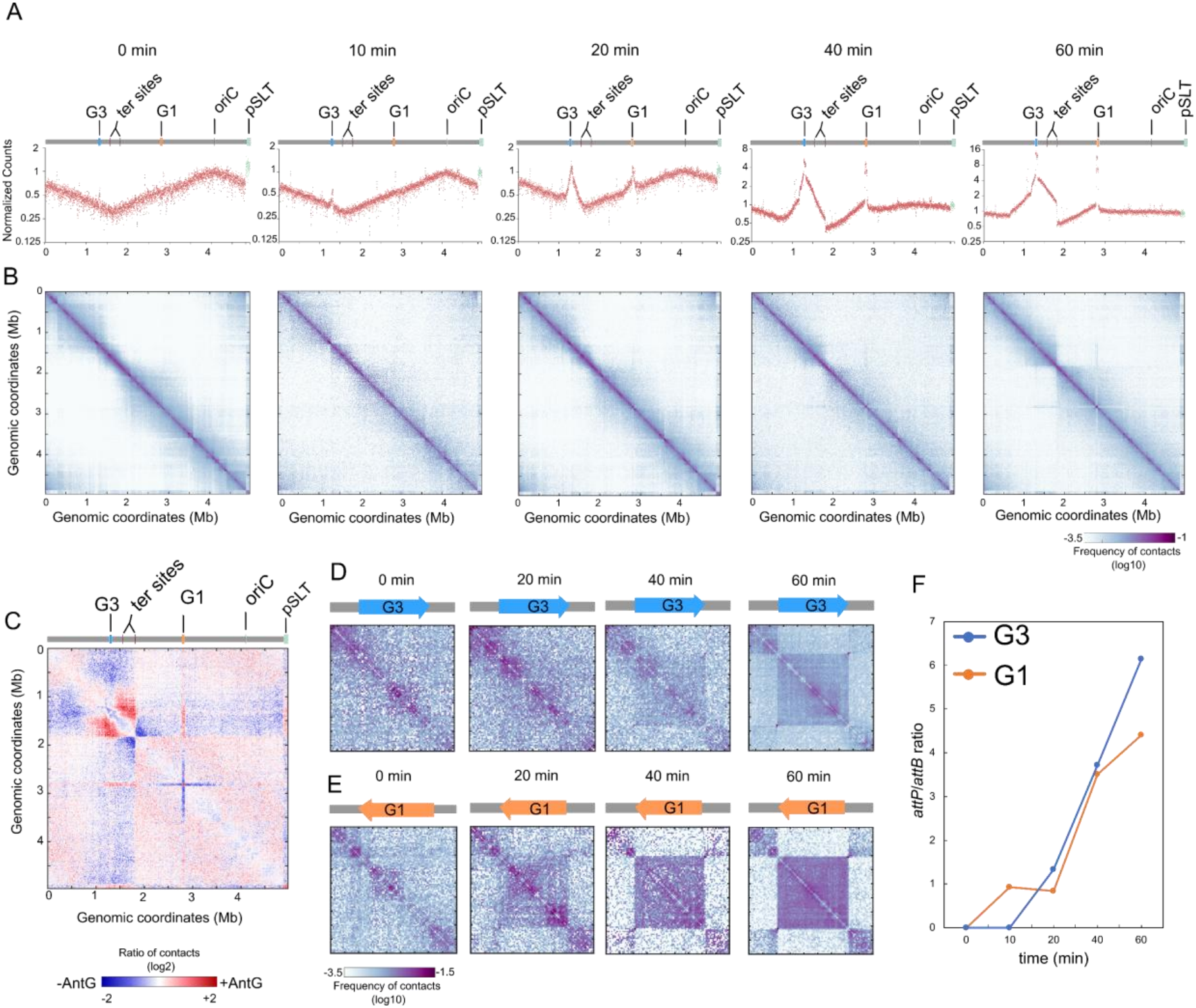
Dynamics of Gifsy-1 and Gifsy-3 activation. A) Replication profiles of the *Salmonella* chromosome before (time 0) and at different time points after *antG* induction. Time points are indicated above the plots. Genomic regions corresponding to Gifsy-3 (G3), Gifsy-1 (G1), *ter* sites, the origin of chromosome replication (*oriC*) and plasmid pSLT are highlighted. Normalized counts are plotted along the y-axis, while genomic coordinates (in Mb) are shown on the x-axis. B) Hi-C contact maps of the *Salmonella* chromosome at 0, 10, 20, 40, and 60 minutes post-induction. Genomic coordinates (in Mb) are displayed on both axes. The colormap represents contact frequency, with darker purple indicating higher contact frequencies. C) Ratio of the Hi-C contact maps at 60 min in the presence of AntG (+AntG) or its absence (-AntG). The color scale represents the log2 fold change in contact frequency, with red indicating increased contacts and blue indicating decreased contacts, while white shows no changes. D) Zoom-in of the Hi-C map focusing on the Gifsy-3 region, highlighting changes in local chromatin organization upon induction. Above the matrices, the arrow indicates the orientation of Gifsy-3 genomes, with the phage origin of replication at the tail of the arrow. E) Zoom-in of the Hi-C map focusing on the Gifsy-1 region, highlighting changes in local chromatin organization upon induction. Above the matrices, the arrow indicates the orientation of Gifsy-1 genomes, with the phage origin of replication at the tail of the arrow. F) Gifsy-3 and Gifsy-1 *attP/attB* ratios obtained from gDNA sequencing data (MFA) at the indicated timepoints before and after activation. Values were calculated using merged data from two independent experiments.

To determine how phage excision and replication are related to the MFA profile shown in Figure 2A, we calculated the *attP/attB* ratio for Gifsy-1 and Gifsy-3 from raw MFA sequencing reads (Figure 2F). Gifsy-3 excision started to be evident at 20 min post-induction, when the chromosomal regions flanking Gifsy-3 were already strongly amplified (Figure 2A, 2F and Supplementary Table 1). A comparable *attP/attB* ratio was observed for Gifsy-1 at 10 and 20 min post-induction, despite the absence of substantial amplification of the regions flanking the Gifsy-1 genome at these time points (Figure 2A, 2F and Supplementary Table 1). Altogether, these results indicate that Gifsy-3 undergoes extensive amplification of chromosomal segments flanking its insertion site, whereas Gifsy-1 exhibits only limited escape replication at 20 min post-induction, followed by amplification mainly confined to its own genome at 40 and 60 min. Together with the detection of *attP* sites as early as 10 min, this pattern suggests that Gifsy-1 replicates substantially in its excised form at later time points. Despite their differences in the extent of their replication within the chromosome, the *attP/attB* ratios of Gifsy-1 and Gifsy-3 genomes are similar at 20 and 40 min post-induction (Figure 2F and Supplementary Table 1).

### Prophage activation promotes changes in host genome folding

We next investigated the consequences of Gifsy activation on the host chromosome by performing Hi-C at different time points after Gifsy-3 and Gifsy-1 activation. Hi-C matrices were generated before induction (time 0) and at different time points after activation, at 5-kb bin resolution (Supplementary Figure 2A and 3A). The matrices contained several empty bins corresponding to the regions of sequence homology between these two prophages, which comprise 71% of their genomes, complicating the interpretation of Hi-C contacts at these loci. We therefore applied HiCBerg (35), a pipeline that uses contact patterns derived from uniquely mapped read pairs to probabilistically reassign Hi-C reads with multiple possible genomic alignments, thereby recovering contact information from homologous regions (Figure 2B and Supplementary Figure 3A). The rescued Hi-C matrix in the absence of induction revealed the expected 3D folding of the *Salmonella* chromosome, with a constrained *ter* region and a non-*ter* region enriched in long-range DNA contacts (36). This overall 3D organization was conserved at early time points after prophage activation (10 min and 20 min). However, at 40 min and 60 min post-induction we observed a major change around the *ter* region, more specifically in the region associated with Gifsy-3 escape replication, which abruptly ends at position 1,812 kb, matching one of the *ter* sites of the *Salmonella* chromosome (33, 34). To visualize the changes resulting from prophage induction, we calculated the ratio of the normalized contact map of the induced strain at 60 min to that of the non-induced strain. The main change was an increase in the long-range DNA contacts within the *ter* region amplified through escape replication. This increase can be attributed to DNA replication, which has previously been shown to promote long-range DNA contacts (37). This ratio also unveiled increased contacts between this region and Gifsy-1, revealing increased contacts between the entire region in which Gifsy-3 is undergoing escape replication and Gifsy-1 genome sequences (Figure 2B and 2C). The ratio of the contact maps also revealed an apparent increase in contacts between the pSLT plasmid and both replicating phages at this time point.

We next analyzed the chromatin dynamics of Gifsy-3 and Gifsy-1 using rescued Hi-C contact maps at 1-kb resolution (Figure 2D and 2E). At 40 and 60 min post induction, the chromatin of Gifsy-3 and that of Gifsy-1, respectively, each clearly folded into a single domain with loop-like structures at its corners or “corner peaks” (Figure 2D and 2E). Such domains with corner peaks have been associated with circularization of the prophage genome during activation, as previously shown (28). Interestingly, the Gifsy-3 corner peak includes the *int* and *sopF* (host gene) loci, whereas in Gifsy-1 the loop involves *gogB* and part of the *rse* operon (host genes *rseC* and *rseB*). Thus, in both prophages, the loops involve genes located outside of the prophages at one extremity. This observation suggests that the corner peaks are topological structures formed at the extremities of the prophage genome, likely associated with DNA excision, and that may correspond to regions engaged in the excision synapse of the prophage. Altogether, these results support the conclusion that Gifsy-3 and Gifsy-1 excise their genomes at different time points after activation in most cells.

### Gifsy-3 excision is favored in the absence of Gifsy-1

To gain insights into the interplay between Gifsy-3 and Gifsy-1, we examined cell growth, cell morphology and nucleoid organization before and after Gifsy-3 activation in a strain deleted for Gifsy-1 (Gifsy-3^+^ Gifsy-1^-^, Figure 1C and Supplementary Figure 1A-B). Lysis, reflected by a decrease in the OD_600_, was either more extensive or occurred earlier following Gifsy-3 induction in the absence of Gifsy-1 than when both prophages were activated concomitantly. As observed with the strain carrying both prophages (Gifsy-3^+^ Gifsy-1^+^), activation of Gifsy-3 alone resulted in cell elongation and nucleoid decompaction 40 min after activation (Supplementary Figure 1).

MFA and Hi-C analyses were subsequently performed on the Gifsy-3^+^ Gifsy-1^-^ strain at different time points after activation to explore how Gifsy-3 escape replication affects chromosome replication and folding in the absence of Gifsy-1 (Figure 3A, 3B and Supplementary Figure 2B). MFA revealed that, upon activation, Gifsy-3 exhibits an escape replication pattern similar to that observed in the presence of Gifsy-1. Specifically, Gifsy-3 escape replication began as early as 10 min post-induction and by 40 min, it dominated over replication of the host chromosome and plasmid. Furthermore, Gifsy-3 replication showed a similar abrupt decay in copy number towards the *ter* site located at 1,812 kb, as observed in the Gifsy-1^+^ background (Figure 2A), as well as a comparable biphasic decay in the opposite direction. In addition, Hi-C revealed that at 40 and 60 min, the loci engaged in Gifsy-3 escape-replication showed an enrichment in long-range DNA contacts that ended abruptly in the vicinity of the *ter* site at 1,812 kb (Figure 3B and 3C), as also observed when Gifsy-1 and Gifsy-3 were concomitantly activated (Figure 2C). In the absence of Gifsy-1, the genome of Gifsy-3 could be unambiguously mapped, allowing us to observe Gifsy-3 chromatin dynamics upon activation without applying HiCBerg (35). Interestingly, at 40 and 60 min post activation, we observed the formation of a domain with corner peaks, highlighting contacts between segments flanking Gifsy-3 genome (Figure 3D). This indicates that a domain likely involved in Gifsy-3 excision is visible earlier in Hi-C maps when Gifsy-1 is absent and includes the Gifsy-3 *int* gene and the host gene *sopF*. Furthermore, quantification of the *attP and attB* sites revealed earlier excision (and replication of the excised genome) of Gifsy-3 than in the presence of Gifsy-1 (Supplementary Table 1).

**Figure 3.**
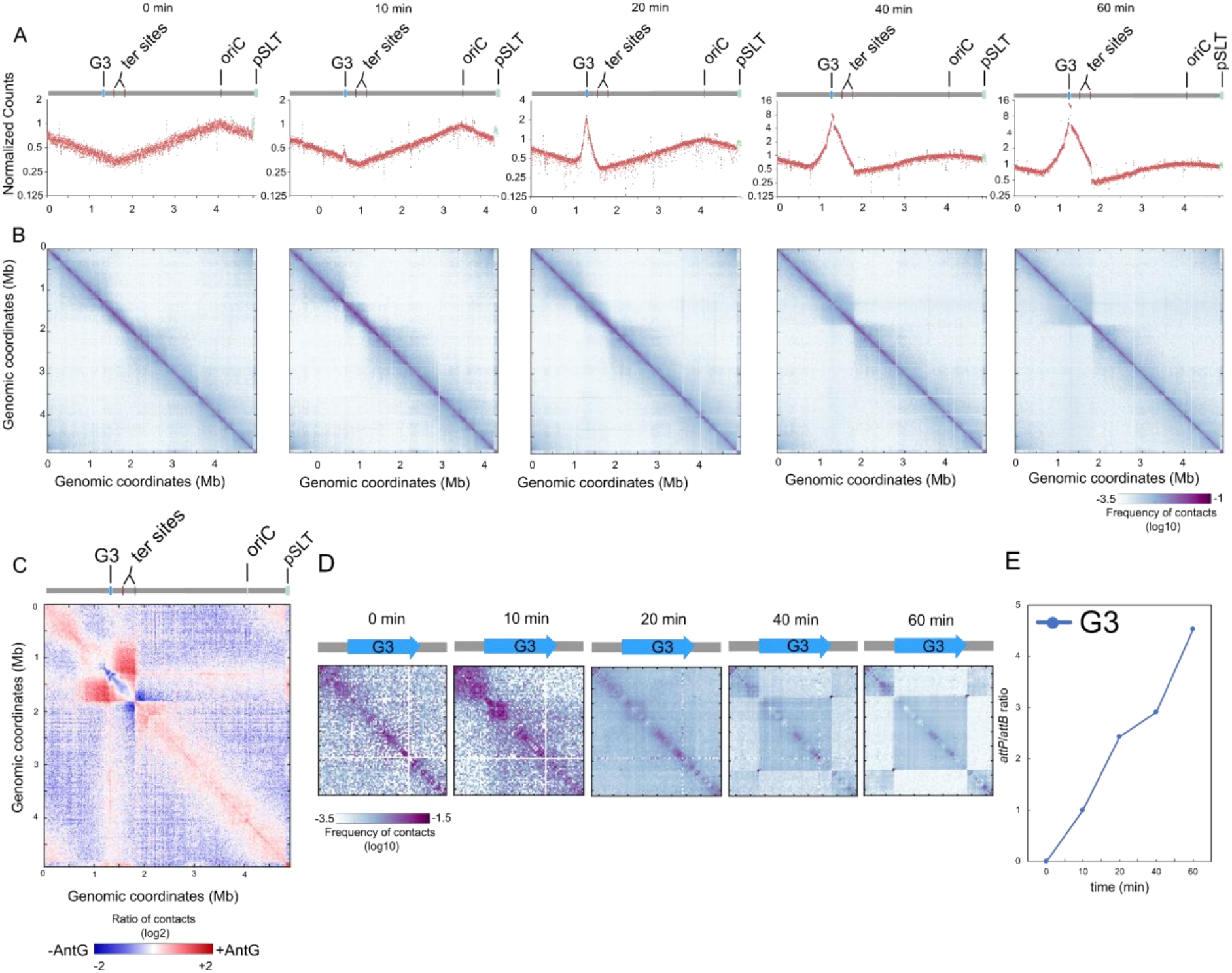
Dynamics of Gifsy-3 activation in the absence of Gifsy-1. A) Replication profiles of the *Salmonella* chromosome before (time 0) and at 10, 20, 40, and 60 minutes after AntG induction. Time points are indicated above each plot. Genomic regions corresponding to Gifsy-3 (G3), *ter* sites, the origin of chromosome replication (*oriC*) and plasmid pSLT are highlighted. Normalized counts are plotted along the y-axis, while genomic coordinates (in Mb) are shown on the x-axis. B) Hi-C contact maps of the *Salmonella* chromosome at 0, 10, 20, 40, and 60 minutes post-*antG* induction. Genomic coordinates (in Mb) are displayed on both axes. The colormap represents contact frequency, with darker purple indicating higher contact frequencies. C) Ratio of Hi-C contact maps comparing conditions with (+AntG) and without (-AntG) induction after 60 minutes. The color scale represents the log2 fold change in contact frequency, with red indicating increased contacts and blue indicating decreased contacts, while white shows no changes. D) Zoom-in of the Hi-C map focusing on the Gifsy-3 region, highlighting changes in local chromatin organization upon induction. Above the matrices, the arrow indicates the orientation of Gifsy-3 genomes, with the phage origin of replication at the tail of the arrow. E) Gifsy-3 *attP/attB* ratios obtained from gDNA sequencing data (MFA) at the indicated timepoints before and after activation. Values were calculated using merged data from two independent experiments.

Altogether, our results reveal that Gifsy-3 escape replication is independent of Gifsy-1. At early time points, escape replication is associated with the formation of long-range DNA contacts, promoting changes in the 3D folding of the *Salmonella ter* region. In addition, in the absence of Gifsy-1, Gifsy-3 activation leads to the formation of a domain with corner peaks that is visible by Hi-C at earlier timepoints than in its presence, indicative of earlier excision. Despite this, the overall Gifsy-3 *attP/attB* ratio was similar in both backgrounds.

### Gifsy-3 controls the Gifsy-1 replication program

To gain further insights into the interplay between Gifsy-3 and Gifsy-1, we examined cell growth, cell morphology and nucleoid organization before and after Gifsy-1 activation in a strain deleted for Gifsy-3 (Gifsy-3^-^ Gifsy-1^+^, Figure 1C and Supplementary Figure 1A-B). By following OD_600_ after activation of Gifsy-1, we observed that in the absence of Gifsy-3, *Salmonella* cell lysis was evident after 60 min of phage activation (Figure 1C). Interestingly, the reduction of OD_600_ in the strain lacking Gifsy-3 was more severe than in that lacking Gifsy-1, although both strains showed a similar phenotype concerning cell length and nucleoid decompaction (Supplementary Figure 1).

The effect of Gifsy-1 activation on the replication of the host chromosome was assessed in the absence of Gifsy-3 (Gifsy-1^+^ Gifsy-3^-^ strain). MFA profiles of the Gifsy-1⁺ Gifsy-3^-^ strain showed evidence of Gifsy-1 escape replication as early as 20 min after induction of *antG* expression (Figure 4A, Supplementary Figure 2C). The resulting copy-number profile was asymmetric (Figure 4A). At 60 min post-induction, the flank extending towards *oriC* showed a sharp decline near the Gifsy-1 boundary, followed by a more gradual decrease across the adjacent chromosomal region. This asymmetric profile could arise from head-on replication–transcription conflicts and/or the collision between replication forks. In the opposite direction, copy number progressively decreased towards the *ter* site at 1,562 kb (Figure 4A). We also measured the Gifsy-1 *attP/attB* ratio in the absence of Gifsy-3. This ratio was 3.8- and 7.4-fold higher at 40 and 60 min post-activation, respectively, than at the corresponding time points in the presence of Gifsy-3 (Figure 4E and Supplementary Table 1). Together with the MFA profiles, these results show that Gifsy-3 controls the replication dynamics of Gifsy-1.

**Figure 4.**
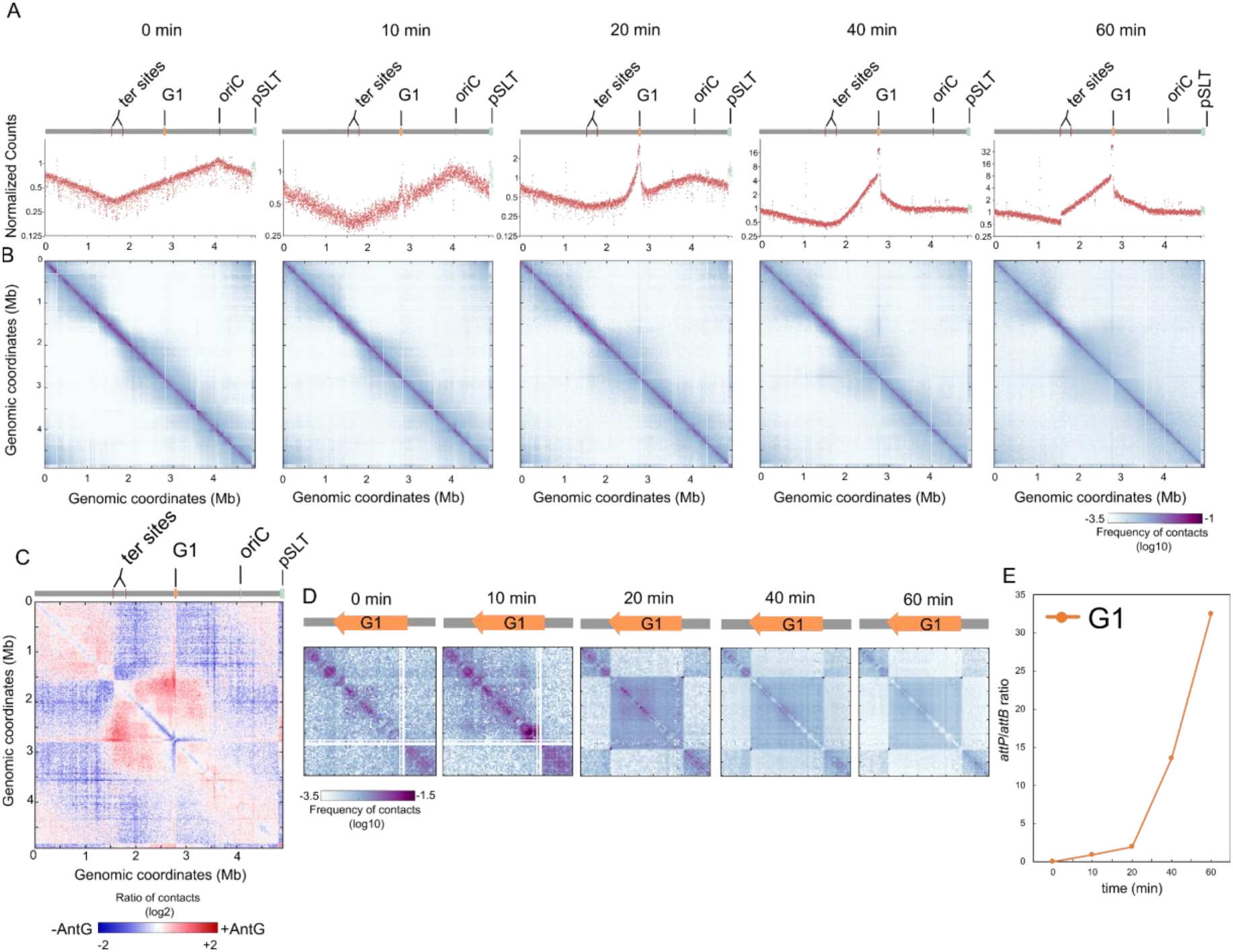
Dynamics of Gifsy-1 activation in the absence of Gifsy-3. A) Replication profiles of the *Salmonella* chromosome before (time 0) and at 10, 20, 40, and 60 minutes after AntG induction. Time points are indicated above each plot. Genomic regions corresponding to Gifsy-1 (G1), *ter* sites, the origin of chromosome replication (*oriC*) and plasmid pSLT are highlighted. Normalized counts are plotted along the y-axis, while genomic coordinates (in Mb) are shown on the x-axis. B) Hi-C contact maps of the *Salmonella* chromosome at 0, 10, 20, 40, and 60 minutes post-*antG* induction. Genomic coordinates (in Mb) are displayed on both axes. The colormap represents contact frequency, with darker purple indicating higher contact frequencies. C) Ratio of the Hi-C contact maps at 60 min in the presence of AntG (+AntG) or its absence (-AntG). The color scale represents the log2 fold change in contact frequency, with red indicating increased contacts and blue indicating decreased contacts, while white shows no changes. D) Zoom-in of the Hi-C map focusing on the Gifsy-1 region, highlighting changes in local chromatin organization upon induction. Above the matrices, the arrow indicates the orientation of Gifsy-1 genomes, with the phage origin of replication at the tail of the arrow. E) Gifsy-1 *attP/attB* ratios obtained from gDNA sequencing data (MFA) at the indicated timepoints before and after activation. Values were calculated using merged data from two independent experiments.

The impact of Gifsy-1 escape replication on chromosome folding was analyzed by Hi-C in the Gifsy-1^+^ Gifsy-3^-^ strain before and after Gifsy-1 activation (Figure 4B-C, Supplementary Figure 2C). Contact maps show changes in the global folding of the chromosome after 20 min of Gifsy-1 activation, mainly in the loci surrounding Gifsy-1 that are concomitantly replicated with this prophage before excision. Interestingly, the contact matrices also revealed increased contacts between the Gifsy-1 genome and the host genome.

Additionally, 1-kb-bin-resolution Hi-C matrices showed that, when Gifsy-1 was activated in the absence of Gifsy-3, a clear domain with corner peaks was formed at earlier time points than in the presence of Gifsy-3, indicative of earlier excision (20 min versus 40 min post-activation; Figure 4E and Figure 2E, respectively). Also, the Gifsy-1 *attP/attB* ratio increased considerably after 20 min of activation in the absence of Gifsy-3 (Figure 4D and Figure 2F and Supplementary Table 1). To confirm that this Hi-C signature is a consequence of Gifsy-1 excision, we examined the phenotype, replication and 3D chromosome folding of a Gifsy-1Δ*xis-int* deletion mutant (Supplementary Figure 1, Supplementary Figure 4 and Figure 5). MFA in the presence of Gifsy-3 and the Gifsy-1Δ*xis-int* deletion showed a profile similar to that of active Gifsy-1 in the absence of Gifsy-3 (Figure 4A and Figure 5A). Notably, the profile of Gifsy-3 replication upon activation in the Gifsy-1Δ*xis/int* deletion background was similar to that of Gifsy-3 in the presence of WT Gifsy-1 or its absence, including the *attP/attB* ratios (Figure 5F and Supplementary Table 1). Furthermore, rescued Hi-C contact matrices at 1-kb resolution showed that, when Gifsy-1 cannot excise, neither a Gifsy-1 domain encompassing the whole genome nor corner peaks were formed, confirming that this structure is associated with Gifsy-1 genome domain formation during excision and subsequent replication (Figure 5E).

**Figure 5.**
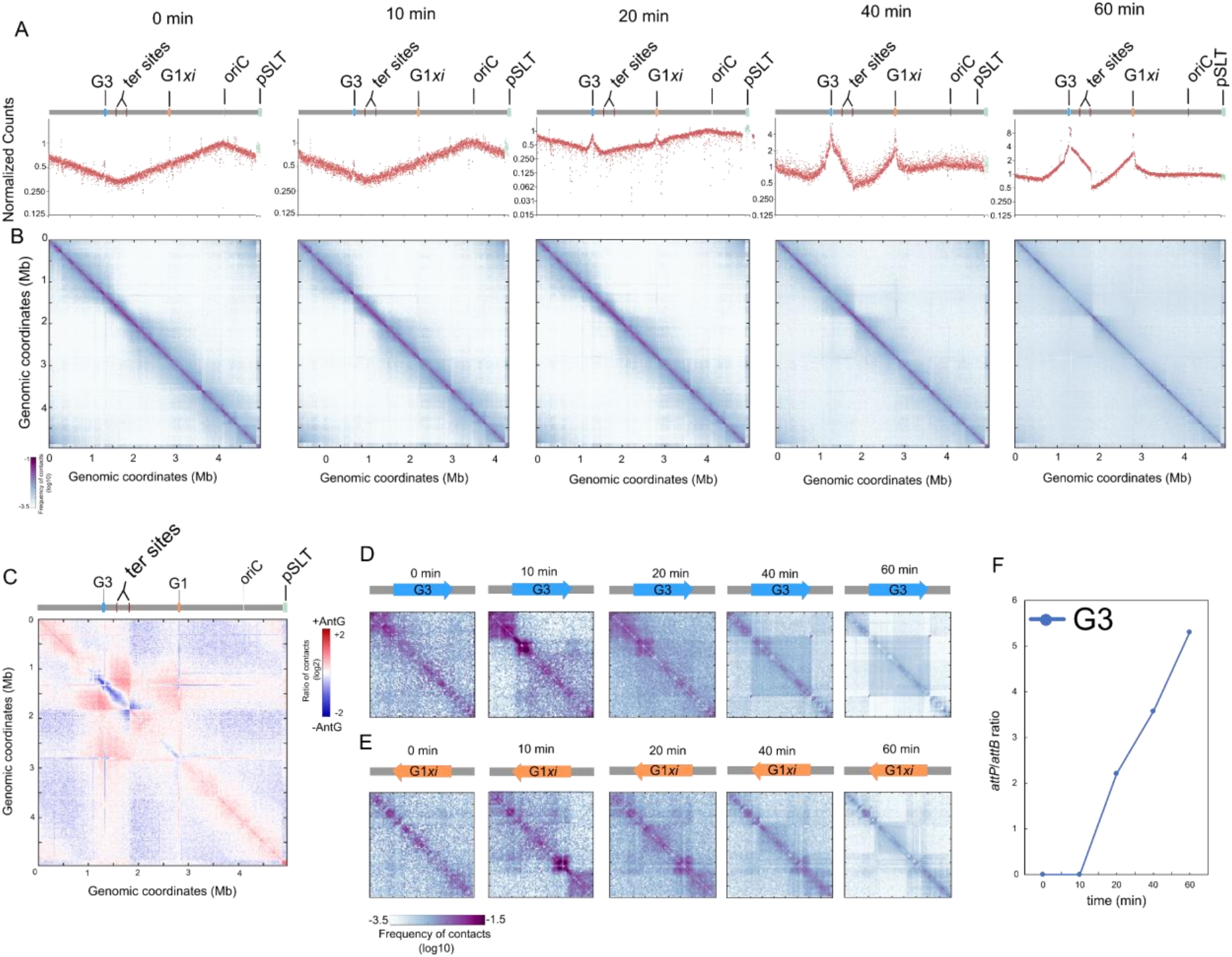
Dynamics of Gifsy-1 *xis/int* mutant activation. A) Replication profiles of the *Salmonella* chromosome before (time 0) and at different time points after *antG* induction. Time points are indicated above the plots. Genomic regions corresponding to Gifsy-3 (G3), Gifsy-1 *xis/int* (G1*xi*), *ter* sites, the origin of chromosome replication (*oriC*) and plasmid pSLT are highlighted. Normalized counts are plotted along the y-axis, while genomic coordinates (in Mb) are shown on the x-axis. B) Hi-C contact maps of the Salmonella chromosome at 0, 10, 20, 40, and 60 minutes post-induction. Genomic coordinates (in Mb) are displayed on both axes. The colormap represents contact frequency, with darker purple indicating higher contact frequencies. C) Ratio of the Hi-C contact maps at 60 min in the presence of AntG (+AntG) or its absence (-AntG). The color scale represents the log2 fold change in contact frequency, with red indicating increased contacts and blue indicating decreased contacts, while white shows no changes. D) Zoom-in of the Hi-C map focusing on the Gifsy-3 region, highlighting changes in local chromatin organization upon induction. Above the matrices, the arrow indicates the orientation of Gifsy-3 genomes, with the phage origin of replication at the tail of the arrow. E) Zoom-in of the Hi-C map focusing on the Gifsy-1*xis/int* region, highlighting changes in local chromatin organization upon induction. Above the matrices, the arrow indicates the orientation of Gifsy-1 genomes, with the phage origin of replication at the tail of the arrow. F) Gifsy-3 *attP/attB* ratios obtained from gDNA sequencing data (MFA) at the indicated timepoints before and after activation. Values were calculated using merged data from two independent experiments.

To summarize, our study revealed that, in the absence of Gifsy-3, Gifsy-1 changes its replication program, substantially increasing the number of circularized genomes after 20 min of activation, increasing host cell lysis and promoting a global change in the 3D folding of the host chromosome. Furthermore, these results show that escape replication allows Gifsy-1 to rapidly increase its copy number.

### Gifsy-1 requires functional excision machinery to delay the appearance of the Gifsy-3 excision-associated Hi-C signature

MFA analyses revealed that, if Gifsy-1 cannot excise (Gifsy-3⁺, Gifsy-1Δ*xis-int*), the replication profile of Gifsy-3 upon activation was similar to that observed in the presence of WT Gifsy-1 or in its absence (Figures 2A, 3A and 5A). Furthermore, Hi-C analyses revealed that Gifsy-3 activation induced similar changes in the global 3D organization of the *Salmonella* chromosome in these genetic backgrounds, including the formation of a sharp boundary at the *ter* site located at position 1,812 kb (Figures 5B–C, Supplementary Figure 2D). However, closer inspection of Hi-C maps at 1-kb resolution revealed that a distinct Gifsy-3 domain with corner peaks emerged earlier in the absence of Gifsy-1 or in the Gifsy-1Δ*xis/int* background than in WT cells (40 min versus 60 min; Figure 3D and Figure 5D versus Figure 2D). These observations suggest that the ability of Gifsy-1 to excise delays the formation of a clear Gifsy-3 domain associated with circularization and excision at the population level. Despite this difference in the timing of domain formation, Gifsy-3 *attP/attB* ratios were comparable across the genetic backgrounds examined (Supplementary Table 1; Figures 2F, 3E, and 5F). One possible explanation is that Gifsy-3 replication occurs preferentially *in situ* in the presence of WT Gifsy-1, whereas replication after excision is favored in the absence of Gifsy-1 or when Gifsy-1 cannot excise. This could allow Gifsy-3 to maintain similar levels of replication despite the delay in the formation of the excised Gifsy-3 domain. Altogether, these data support reciprocal effects on prophage development and the timing of appearance of excision-associated Hi-C signatures.

### Chromosome conformation capture reveals increased contacts between Gifsy-1, Gifsy-3 and the host genome

Hi-C maps represent contact frequencies between genomic loci, and log_2_ ratios of Hi-C maps obtained under different conditions allow differences in contact patterns to be qualitatively determined. However, these ratios can also visually accentuate such differences. To further dissect the interplay between active Gifsy-1 and Gifsy-3, we generated virtual 4C profiles (38) for each prophage across the genetic backgrounds studied, examining the contact frequencies along the *Salmonella* chromosome. Virtual 4C profiles obtained 60 min after activation were compared with those obtained in the absence of activation (Supplementary Figure 5). In the WT background, prophage activation was associated with increased contact frequencies between Gifsy-1 and Gifsy-3, as well as between these prophages and additional regions of the host chromosome surrounding their genomic locations (Supplementary Figure 5A and 5D, upper panels). To further assess these changes, we calculated the log₂ ratio between the contact profiles at 60 min after activation and those obtained without activation, and identified genomic regions showing more than a twofold increase in contact frequency (Supplementary Figure 5, lower panels). The broad contact enrichment observed in WT was attenuated in the Gifsy-1Δ*xis-int* background, where both viewpoints showed only modest increases around the *ter* region, below the twofold threshold (Supplementary Figure 5C and 5F). In the absence of either prophage, contact enrichment involving the remaining prophage was predominantly localized near or between the *ter* sites, indicating a preferential association with this chromosomal region (Supplementary Figure 5B, 5E).

The contact-map ratios also suggested increased contacts between pSLT and the prophage regions, which we further examined using virtual 4C analysis. To determine whether these contacts increased more than twofold, we plotted virtual 4C profiles using pSLT as the viewpoint in all the genetic backgrounds studied, at 60 min with or without prophage activation (Supplementary Figure 6) and calculated the log_2_ ratio of the two conditions. In contrast to the changes observed for the prophages and the host chromosome, these profiles did not show broad enrichment of pSLT–chromosome contacts above the twofold threshold.

Together, these observations suggest that prophage presence and the ability of Gifsy-1 to excise influence the distribution of contacts between the prophages and the host chromosome and support an interplay between the active Gifsy-1 and Gifsy-3 prophages.

### Gifsy-3 controls the Gifsy-1 replication program to assure its own production

Our results have revealed that Gifsy-3 is capable of controlling the replication program of Gifsy-1, leading to a delay in host lysis compared with strains in which only a single prophage is activated. We reasoned that this strategy could lead to an advantage to Gifsy-3 by allowing it to produce more virions in the presence of Gifsy-1, before the host cell lyses. To address this question, we monitored prophage activation at the single-cell level, using GFP or mCherry fluorescent protein fusions to the tail fiber assembly (*tfa*) genes of both prophages. Although the TFA proteins are not structural components of the mature virions, the fusions provide sensitive reporters of phage activation.

Examination of AHTc-treated cells by flow cytometry and fluorescence microscopy confirmed the interference between Gifsy-1 and Gifsy-3 (Figure 6 & Supplementary Figure 7). Specifically, these analyses showed that reporter expression was delayed in the strain carrying both prophages compared with strains carrying only one of them (Figure 6A to 6D). Furthermore, analyses of the activation rate of either prophage in the absence of the other revealed different activation kinetics (Figure 6C and 6D). While phage Gifsy-1 accumulation was maximal after 60 min of activation, Gifsy-3 production increased significantly at 80 min and reached a maximum at 100 min, highlighting a delay in Gifsy-3 production compared with Gifsy-1. Flow cytometry analyses of the double lysogen showed that, up to 80 min post-induction, the majority of cells produced Gifsy-1, with approximately 20% of the cells containing both phages (Figure 6A and B), indicating that Gifsy-1 production prevailed during this period. However, at 100 min post-activation, the number of cells containing only Gifsy-1 decreased concomitantly with a burst in Gifsy-3 production, including a small fraction of cells (approximately 20%) expressing only Gifsy-3 (Figure 6A and 6B). These results highlight the fact that Gifsy-3 and Gifsy-1 development is a coordinated process, with Gifsy-1 accumulation starting earlier and Gifsy-3 becoming predominant at later time points. We propose that the control of the Gifsy-1 replication program by Gifsy-3 contributes to limiting Gifsy-1 copy number, delaying host cell lysis, thereby providing more time for Gifsy-3 production.

**Figure 6.**
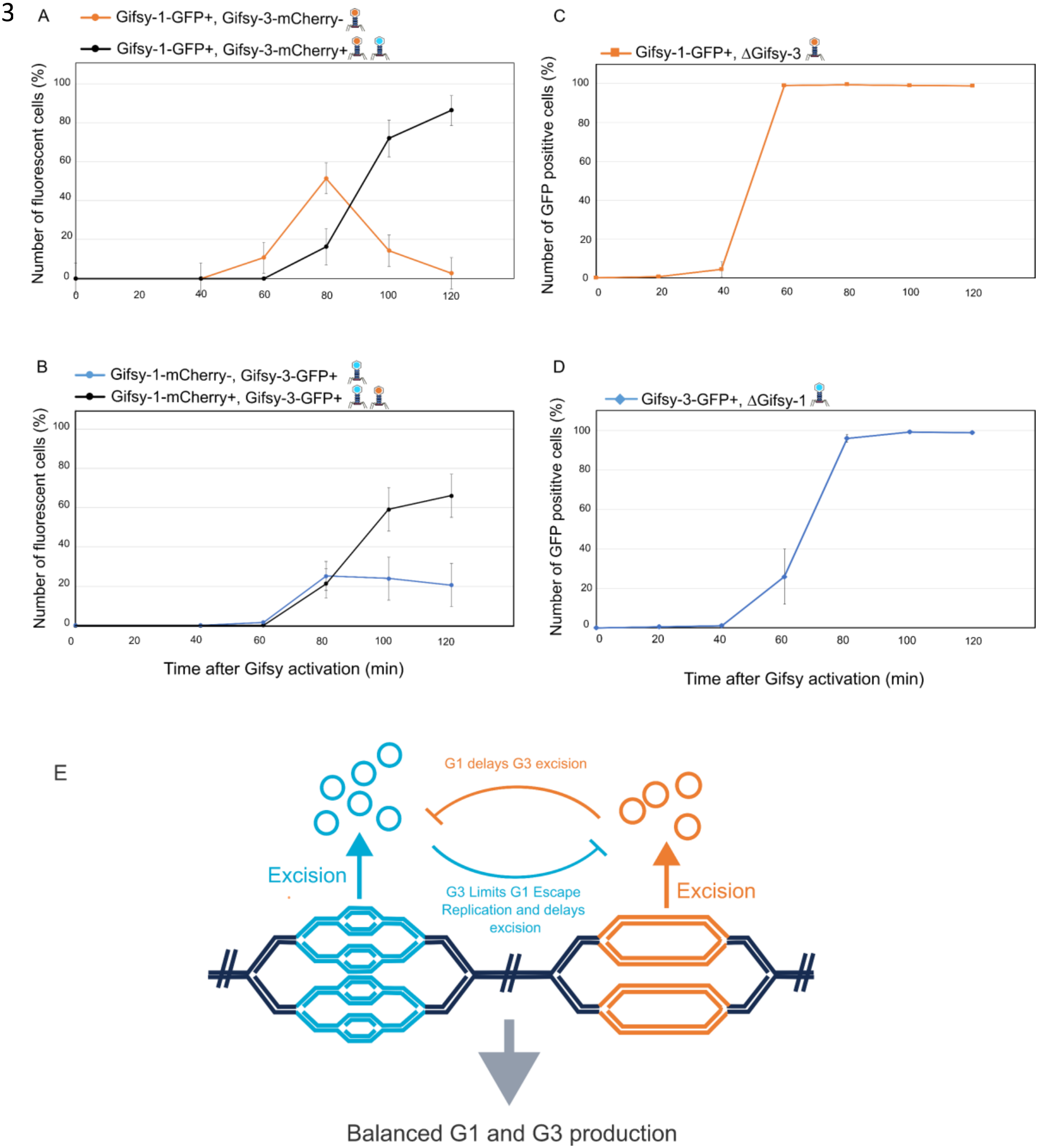
Timing of Gifsy-1 and Gifsy-3 production. A) Percentage of GFP+ and mCherry+ cells for strains expressing only Gifsy-1-GFP (orange) or both Gifsy-1-GFP and Gifsy-3-mCherry (black). Error bars indicate standard deviation of three independent replicates. B) Percentage of GFP+ cells for the strain expressing Gifsy-1-GFP in the absence of Gifsy-3 (ΔGifsy-3). Error bars indicate standard deviation of three independent replicates. C) Percentage of GFP+ and mCherry+ cells for strains expressing only Gifsy-3-GFP (blue) or both Gifsy-1-mCherry and Gifsy-3-GFP (black). Error bars indicate standard deviation of three independent replicates. D) Percentage of GFP+ cells for the strain carrying Gifsy-3-GFP in the absence of Gifsy-1 (ΔGifsy-1). Error bars indicate standard deviation of three independent replicates. E) Proposed model of the interplay between Gifsy-1 (orange) and Gifsy-3 (cyan) during concomitant activation. Gifsy-3 limits Gifsy-1 escape replication, and both prophages delay the excision of their co-resident partner. Replication forks represent amplification of integrated prophages (in blue and orange) and flanking host DNA (dark blue), whereas circles represent excised phage genomes. Gifsy-3 and Gifsy-1 interplay contributes to delayed lytic development of both prophages. The schematic summarizes population-level observations and does not imply synchronous behavior in all cells.

## DISCUSSION

Prophage induction is commonly studied by triggering the bacterial SOS response, typically through exposure to DNA-damaging agents such as mitomycin C, hydrogen peroxide, or UV irradiation (18, 20, 29, 31). Although this approach efficiently activates prophages, it also profoundly perturbs the host cell, making it difficult to distinguish consequences of prophage induction from those of the underlying DNA damage and the associated stress response. Here, we bypassed the SOS response and directly activated the lytic switch of the lambdoid prophages Gifsy-1 and Gifsy-3 by expressing their antirepressor gene, *antG* (14), from a *Ptet* promoter. This strategy allowed us to follow prophage activation in the absence of DNA damage and, importantly, to examine the behavior of each prophage in the presence or absence of its co-resident partner. We thereby characterized the replication program of Gifsy-1 and Gifsy-3, uncovered physical interactions between replicating prophage genomes and the host chromosome, and revealed a competitive interaction between the two prophages.

We have characterized the replication programs of Gifsy-1 and Gifsy-3 and shown that in the absence of Gifsy-3, Gifsy-1 escape replication appears to provide a strategy for rapidly increasing genome copy number by allowing the excision of multiple phage genomes that can subsequently undergo further replication. Although Gifsy-3 escape-replicates, it does not appear to benefit from this strategy, at least under the conditions examined. The presence of Gifsy-1 does not substantially alter the overall replication profile or final *attP/attB* ratios of Gifsy-3. However, the presence of Gifsy-1 delays Gifsy-3 excision at the population level as shown by the later appearance of a clear Gifsy-3 genome circularization signature in Hi-C maps, and a corresponding delay in host cell lysis. Together, these findings suggest that Gifsy-1 limits productive Gifsy-3 development without substantially affecting Gifsy-3’s overall replication, but probably by delaying its excision. This may result from the activity of the Gifsy-1-encoded Phage Competition Element PCE RemAIN (Sargen and Helaine, 2024), or from additional anti-phage systems that remain to be identified. In contrast, Gifsy-3 has a much stronger effect on Gifsy-1, reducing the number of Gifsy-1 circular genomes by more than sevenfold and thereby profoundly reshaping its replication program. We propose that Gifsy-3 limits Gifsy-1 escape replication, thereby delaying the formation of the excision complex at the population level and reducing the accumulation of circularized genomes (Fig. 6E). In this model, most Gifsy-1 genome amplification would occur after excision. Two antiphage systems have been identified in Gifsy-3 to date, RemS and PokE (11). However, it is unlikely that these systems directly regulate the Gifsy-1 replication cycle, since they have been described as phage defense systems acting through abortive infection, and consequently promoting host lysis. Therefore, the molecular mechanism underlying this effect remains unknown.

An alternative (or additional) explanation for the competition between Gifsy prophages may stem from the fact that they must share common host resources. Similar to λ phage, Gifsy prophages initiate replication within the *O* gene, where the O protein (the replication initiator) binds the *ori* region and forms a nucleoprotein complex known as the “O-some”. The P helicase loader then recruits the DnaB helicase to the O-some, leading to the formation of the pre-primosome and marking the early stages of phage DNA replication (39). A well-known strategy of phages is to encode P proteins with higher affinity for the DnaB helicase than the host loader, DnaC, thereby favoring recruitment of the host replication machinery to phage DNA (40, 41). It is therefore possible that Gifsy-3 has evolved a P protein with higher affinity for the host helicase than the Gifsy-1 P protein, allowing it to preferentially recruit DnaB and indirectly limiting Gifsy-1 in situ replication. Determining whether competition for the host replication machinery underlies the antagonistic interaction between Gifsy-3 and Gifsy-1 will be an important focus of future work.

At the global scale, Gifsy activation produces extensive changes in the host chromosome organization, including long-range contacts extending into regions undergoing escape replication. A particularly interesting region in which this was observed is the *ter* region, where Gifsy-3 is integrated. Similarly to *E. coli*, the *ter* region of *Salmonella* displays characteristic folding properties due to the presence of the MatP protein, which binds specifically to *matS* sites scattered throughout the terminus region (42–44). In particular, one of the roles of the MatP/*matS* complex is to exclude MukBEF from the terminus region, thereby restricting the long-range DNA contacts promoted by this condensin complex (45–47). Our results reveal a marked increase in long-range DNA contacts within the terminus region when Gifsy-3 escape replicates, suggesting that initiating several rounds of DNA replication reduces the residence time of MatP on the chromosome, thereby favoring MukBEF loading, consistent with evidence that MukBEF preferentially associates with newly replicated regions (37, 48). In addition, DNA replication itself has been shown to promote long-range contacts (37). Therefore, both mechanisms could contribute to the observed changes in *ter* conformation.

Hi-C revealed extensive contacts between the genomes of Gifsy-1, Gifsy-3 and the host chromosome after 60 min of concomitant activation. At this time point, Gifsy-3 undergoes extensive escape replication, whereas Gifsy-1 replicates mainly after excision. This contact pattern was not observed in the Gifsy-1Δ*xis/int* mutant, suggesting that these interactions involve excised forms of Gifsy-1 with Gifsy-3 predominantly, but not necessarily exclusively, replicating in situ. Specific phage–host genome interactions were recently reported during the infection cycle of the *Pseudomonas aeruginosa* phage PAK_P3 (27). These interactions were proposed to help the phage exploit its host’s cellular machinery and/or interfere with host defense responses. Whether the physical interplay revealed here between Gifsy-1, Gifsy-3 and the host genome contributes to the modulation of Gifsy-1 replication by Gifsy-3 or serves another function remains to be determined.

The genomes of Gifsy prophages share a high degree of homology, and some *Salmonella* strains harbor hybrid Gifsy prophages (49). For instance, in the *S.* Typhimurium strain 4/74, the Gifsy-1 genome is a hybrid of Gifsy-1 and Gifsy-3 from strain ATCC14028, the strain used in this study. The physical interplay between Gifsy-3 and Gifsy-1 revealed here provides a possible mechanism for the generation of such hybrid prophages. Massive DNA replication during prophage activation, particularly during Gifsy-3 escape replication, may generate DNA lesions that are repaired by homologous recombination, potentially producing recombinant or hybrid Gifsy genomes (50).

Finally, contact maps also unveiled a folding signature previously associated with prophage replication (28), although its relation to active excision remained unclear. Here, the absence of a clear domain with corner peaks in the Gifsy-1*xis-int* mutant supports a link between this signature and the excision process. The peaks involve both phage and host regions, raising the possibility that they reflect formation of a synaptic complex formation before completion of excision. Importantly, the absence of a clear Hi-C signature in cells carrying a functional *xis/int* system does not imply that excision does not occur. Excision may occur in only a fraction of the population and therefore fail to generate a detectable population-level signature. Single-cell Hi-C analyses would be required to distinguish between these possibilities and determine whether formation of this chromatin structure is a synchronous event.

From an evolutionary perspective, our results reveal an interplay between the lytic programs of two co-resident prophages activated through the same lytic regulator, AntG. Nevertheless, Gifsy-3 can profoundly reshape the Gifsy-1 replication program, possibly through competition for replisome components and/or modulation of the Gifsy-1 replication program, while Gifsy-1 can reduce productive Gifsy-3 development without substantially altering the overall replication profile of the latter. The ability of Gifsy-3 to modulate the lytic program of a co-resident prophage could therefore contribute to its coexistence with other Gifsy prophages. Thus, the outcome of prophage induction is not determined solely by the intrinsic replication program of each prophage but can also depend on interactions between co-resident prophages. Such interactions may provide an additional layer of regulation of prophage-encoded antiphage systems and may have contributed to the co-evolution of prophages occupying the same bacterial host.

## Methods

### Bacterial strains, plasmids and growth conditions

Salmonella strains used in this work are derived from *Salmonella enterica* serovar Typhimurium strain ATCC 14028s. The genotypes of the relevant strains used are listed in Table S2. Bacteria were cultured at 37 °C in liquid media or on media solidified by the addition of 1.5% (w/v) Difco agar. Lysogeny broth (LB) was used as a complex medium. Strain construction was performed either by generalized transduction using the high-frequency transducing mutant of phage P22, HT105/1 int-201(51) or by λ Red recombineering implemented as described in(52–54). Prophages were induced by addition of Anhydrotetracycline chloride to a final concentration of 0.4 ng/microlitre to cultures in early exponential growth phase (OD600 between 0.1 and 0.3). When needed, antibiotics (Sigma-Aldrich) were included in growth media at the following final concentrations: chloramphenicol, 10 µg/ml; kanamycin monosulphate, 50 µg/ml; sodium ampicillin 100 µg/ml; tetracycline hydrochloride, 25 µg/ml.

### Flow cytometry

Flow cytometry analyses were performed using a CytoFLEX benchtop flow cytometer (Beckman Coulter). Bacterial cultures were grown as described in the previous section. At the indicated time points, 1 mL samples were collected and adjusted to an OD600 of approximately 0.1. Cells were fixed with formaldehyde (3% final concentration) for 30 min at room temperature under rotation. Cross-linking was quenched by adding glycine (500 mM final concentration), followed by an additional 20 min incubation under rotation. Cells were then centrifuged at 4,000 × g for 10 min, washed once with 1 mL of PBS (1×), and resuspended in 1 mL of PBS. Fixed samples were stored at 4°C until analysis, typically overnight, and diluted in PBS to a final concentration of approximately 3 × 10⁷ cells/mL.

Bacterial cells were identified based on their forward and side scatter signals, and fluorescence intensity was measured using the appropriate excitation and emission settings. Since anhydrotetracycline induced a shift in green fluorescence, gating was adjusted for each time point using strain MA13665 as a negative control for both green and red fluorescence. Data were collected from at least 30,000 single events per sample and analyzed using CytExpert v2.50.77. Experiments were performed with at least three independent biological replicates.

### Fluorescence microscopy

After flow cytometry analysis, cells were centrifuged, resuspended in 20 µL of PBS (1×), and spotted onto 1% agarose pads for fluorescence microscopy. The microscopy acquisitions were performed on the ZEISS Axio Observer Z1 using the MetaMorph software (v7.10.5, Molecular Devices). Images were acquired using a 100× oil-immersion Plan-Apochromat objective. Phase-contrast images were taken with an exposure time of 50 ms and GFP and mCherry images were acquired using an HXP lamp at 470 nm and 558 nm, respectively. Detection was performed using a Photometrics Prime BSI CMOS camera and a 1× C-mount.

### High-throughput chromosome conformation capture (Hi-C)

The chromosome conformation capture experiment in this study was adapted from(36) Briefly, ∼2*10^8^ cells were crosslinked with 3% formaldehyde before quenching with glycine at 0.25M final concentration. The crosslinked pellets were thawed, then permeabilised with lysozyme. The treatment was inhibited by SDS at 0.5% final concentration. The chromatin was then digested with HpaII enzyme (C^CGG) before biotinylation and ligation. The proteins bound to the chimeric fragment were denatured overnight. Remaining DNA was later purified with phenol:chloroform: isoamyl alcohol (25:24:1) and resuspended in 1X TE-RNase (130 uL). Hi-C experiments were visualised on a 1% agarose gel for validation. DNA from HiC experiments were fragmented using a Covaris S220 instrument (Duty cycle 5, Intensity 5, cycles/burst 200, time 60 s for 4 cycles). Fragmented DNA was end-repaired, and sequencing adapters were added before library amplification. Finally, the PCR product was purified on QIAGEN MinElute columns. Quality control was performed using the Qubit DNA High Sensitivity kit, TapeStation, and semiquantitative PCR before library pooling. Libraries were sequenced as 75 bp paired-end reads on an Illumina NextSeq 500 system or as 150 bp paired-end reads on an Illumina NovaSeq X Plus Series.

All Hi-C libraries generated in this study are listed in Supplementary Table 3. The number of replicates per experiment is shown in these tables, indicating in each case when replicates were merged to generate the final data used in the analyses.

### Marker Frequency Analysis (MFA)

For MFA, Genomic DNA was extracted from 10 mL (time 0, 10, 20 min or 60 min without induction) or 20 ml (time 40 and 60 min), of exponentially growing bacterial cultures (static growth at 37°C). Cell pellets were resuspended in 400 µL TE (1×) and incubated with 2 µL of ready-to-lyse lysozyme for 20 min at 37°C. Cells were lysed by addition of SDS to a final concentration of 0.5% and incubated for 10 min at room temperature. Genomic DNA was purified by phenol extraction, precipitated with 1/10 volume of 3 M sodium acetate and 2.5 volumes of cold absolute ethanol, washed with 500 µL of 70% ethanol, and resuspended in 140 µL TE containing RNase (1/20 v/v). DNA quality was verified by agarose gel electrophoresis prior to sequencing.

MFA libraries for WT strains were prepared and sequenced as described in (45). The rest of MFA libraries were prepared and sequenced by Novogone.

### MFA analysis

Sequencing reads were mapped to the *Salmonella enterica* serovar Typhimurium ATCC14028s reference genome, and genome-wide coverage profiles were generated as bedGraph files as described previously(55). Coverage was calculated in 1-kb bins across the chromosome. For each sample, read counts were normalized to the total number of mapped reads and subsequently normalized to the coverage at *oriC*. The normalized coverage profiles were used to monitor prophage replication dynamics during activation. All MFA libraries generated in this study are described in Supplementary Table 4. Figures show MFA profiles obtained from the merge of two independent experiments.

### Determination of the number of Gifsy-1 and Gifsy-3 *att*P and *attB* sites

To identify the number of attB and attP sites, we screened the first read (R1) of each paired-end MFA sequencing fragment using Cutadapt 4.7(56). For each sample, we searched separately for the predefined *attB* and *attP* sequences. A read was counted as a match only if it contained the full *attB* or *attP* sequence in the queried orientation, with no mismatches, insertions, or deletions allowed. At each time point, the numbers of reads containing *attP* and *attB* sites were normalized to the total number of read pairs processed by Cutadapt, and the ratio of normalized *attP* to *attB* counts was calculated. The sequences used to determine the *attP* and *attB* sites were the following:

attP_G1:CATCATTGCTCACATC,

attB_G1:GATCATTGCTCACATT,

attP_G3:AATGCTGCGCCACATGCAGTGGTTCGAAGCCGCAGACCTGATTGTTAAAGGTATGGAAGGCGCGATTGCCGCGAAGACCGTGACCTATGACTTC,

attB_G3:GATGCTGCGCCACATGCAGTGGTTCGAAGCCGCAGACCTGATTGTTAAAGGTATGGAAGGCGCGATTGCCGCGAAGACCGTGACCTATGACTTT.

### Hi-C data processing and Normalization

Hi-C data were further analyzed using the OCHA pipeline in R, as described in(38) and in (36). For visualization, contact maps were displayed as log_10-_transformed matrices using MATLAB (2021). The scale bar next to the maps represents the contact frequencies in log_10_. The darker the color, the higher the frequency of contacts between given loci. Custom MATLAB scripts were used to plot the Hi-C matrices. The binning of the contact maps displayed in figures and used for analyses is 5 kb and 1 kb.

Hi-C data for WT and the Gifsy-1 *xis/int* mutant were reconstructed using HiCBerg(35). HiCBerg uses statistical properties inferred from uniquely mapped read pairs to probabilistically assign ambiguous read pairs to candidate genomic positions. Depending on how the contact frequency varies with genomic distance, read orientation, local genomic coverage, and distances to restriction sites, candidate alignment pairs are assigned probabilities, and one configuration is sampled for each ambiguous read pair. Reassigned pairs are then combined with uniquely mapped pairs to generate reconstructed contact maps.

### Ratio of Hi-C contact matrices

To qualitatively compare normalized contact maps, we took a ratio of the matrices. This ratio is computed for each bin of the map by dividing the number of contacts it presents in one condition by the number of contacts in the other condition, and applying a log2 transformation to the resulting matrix. The log2 of the ratio is plotted with a Gaussian filter (H=1). The color code reflects a decrease or increase of contacts in one condition compared to the other (blue or red signal, respectively). No change is represented by a white signal.

### Virtual 4C profiles

Virtual 4C profiles were generated from Hi-C matrices at 5-kb resolution by selecting the bins spanning each prophage or plasmid pSLT. For each genomic bin, contact frequencies with the bins spanning the selected region were averaged, excluding NaN values. Contacts within each selected region were retained. The resulting profiles were plotted along the genome for activated and non-activated conditions at 60 min. To compare both conditions, we calculated the log2 ratio of the mean contact profiles, using only bins with positive and finite values in both conditions. Values above 1 indicate more than a twofold increase in contact frequency after activation.

## Data availability

FASTQ files generated in this study have been deposited in the NCBI Sequence Read Archive (SRA, https://www.ncbi.nlm.nih.gov/sra/) under the accession PRJNA1575668. Scripts used to analyze MFA data are available at 10.5281/zenodo.25014986.

## Acknowledgements

We thank Pascaline Tirand and Fanny Culot for daily help and preparing culture media and to Mounia Kortebi for useful insights and discussions. This work was supported by the French National Research Agency: grant number https://doi.org/10.67599/ANR-20-CE35-0005 and https://doi.org/10.67599/ANR-26-CE12-7293 (to V.S.L). We acknowledge the sequencing and bioinformatics expertise of the I2BC High-throughput sequencing facility, supported by France Génomique (ANR-10-INBS-09). The present work has benefited from Imagerie-Gif Flow cytometry and light microscopy facilities supported by l’Agence Nationale de la Recherche (ANR-24-INBS-0005 FBI (BIOGEN); ANR-11-IDEX-0003-02/ Saclay Plant Sciences). The authors acknowledge the use of AI to assist in the development, debugging, and optimization of custom Bash, R, and MATLAB scripts for bioinformatic data processing and visualization, as well as to improve the clarity of scientific writing. The corresponding author guided the use of this tool, critically reviewed and verified all AI-generated content and code, and takes full responsibility for the final manuscript and the analyses presented.

## Notes

### Competing Interest Statement

The authors have declared no competing interest.

