## Supplementary data for "Interplay between co-resident prophages shapes prophage replication programs and promotes host genome reorganization"



**Supplementary Figure 1. Effect of Gifsy prophage activation on *Salmonella cells***

**Supplementary Figure 2. Chromosomal replication and Hi-C contact maps of *Salmonella* strains at 60 minutes without *antG* expression**

**Supplementary Figure 3. Hi-C matrices without HiCBerg rescue.**

**Supplementary Figure 4. Growth curve of Gifsy-1 *xis/int* mutant during activation.**

**Supplementary Figure 5. Gifsy 4C profiles along the genome in different genetic backgrounds.**

**Supplementary Figure 6. pSLT 4C profiles along the genome in different genetic backgrounds.**

**Supplementary Figure 7: Examples of *Salmonella* cells quantified by cytometry in Figure 6A and 6B.**

**Supplementary Table 1. *attP/attB* ratio for Gifsy-1 and Gifsy-3 across the different genetic backgrounds studied.**

**Supplementary Table 2.** List of strains used in this study

**Supplementary Table 3.** List of Hi-C libraries generated in this study

**Supplementary Table 4.** List of MFA libraries generated in this study

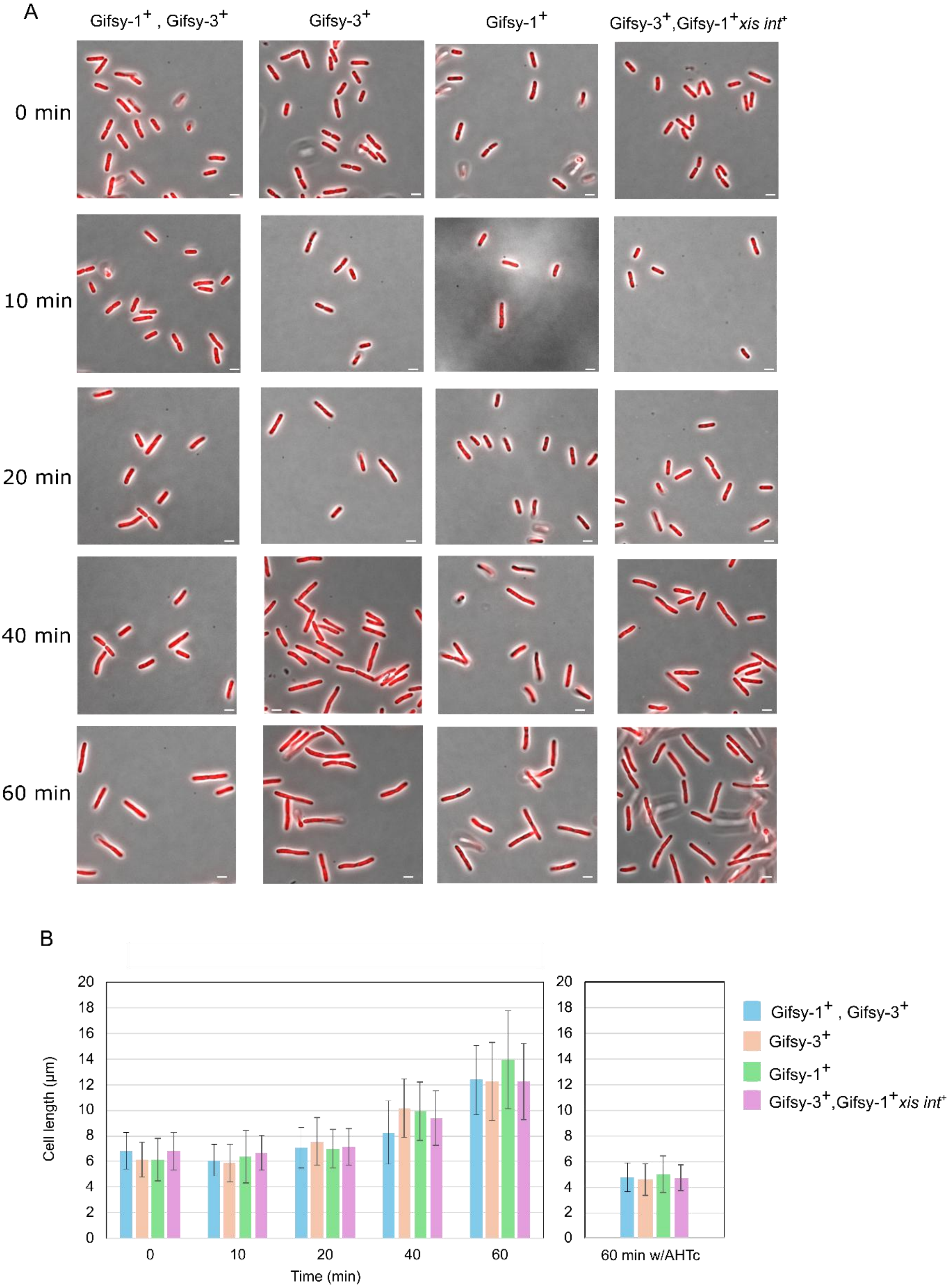



**Supplementary Figure 1.** Effect of Gifsy prophage activation on *Salmonella* nucleoids (A) and cell lengths (B). Cells were grown in LB at 37°C without shaking and samples were taken before (0 min) and 10, 20, 40 and 60min post *antG* induction (left panel) or incubated for 60 min without AHTc (right panel). Error bars indicate standard deviation of three independent replicates. Scale bars represent 4 µm

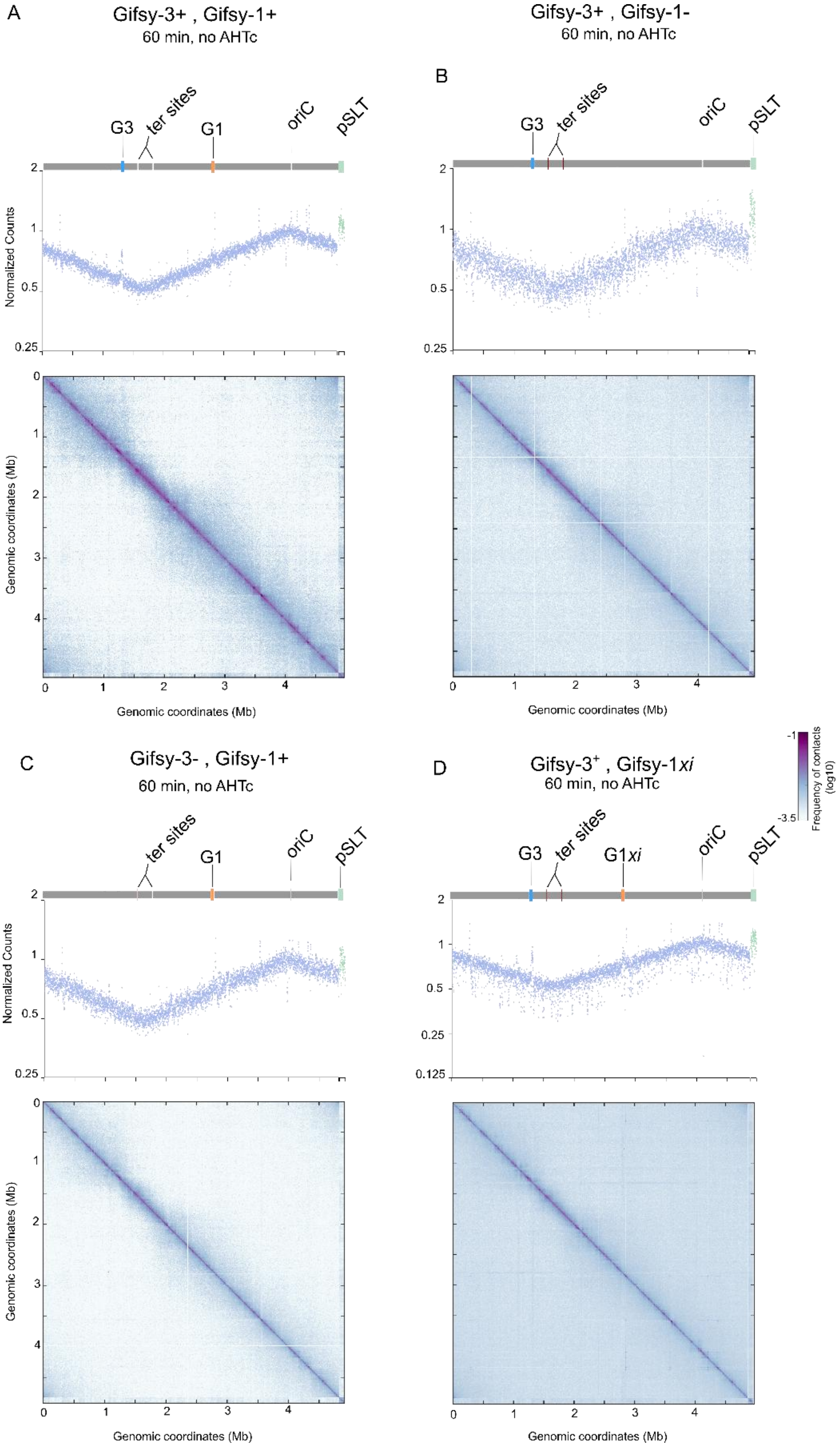


**Supplementary Figure 2. Chromosomal replication and Hi-C contact maps of *Salmonella* strains at 60 minutes without *antG* expression.**

A-D) Replication profiles (upper panels) and Hi-C contact maps (lower panels) of the *Salmonella* chromosome at 60 minutes without *antG* induction in the indicated strains. Above the Hi-C maps, genomic regions for Gifsy-3 (G3), Gifsy-1 (G1), *ter* sites, the origin of chromosome replication (*oriC*) and plasmid pSLT are highlighted. Normalized counts are plotted on the y-axis, and genomic coordinates (in Mb) on the x-axis. Hi-C contact maps display genomic coordinates on both axes, with darker purple indicating higher contact frequencies.

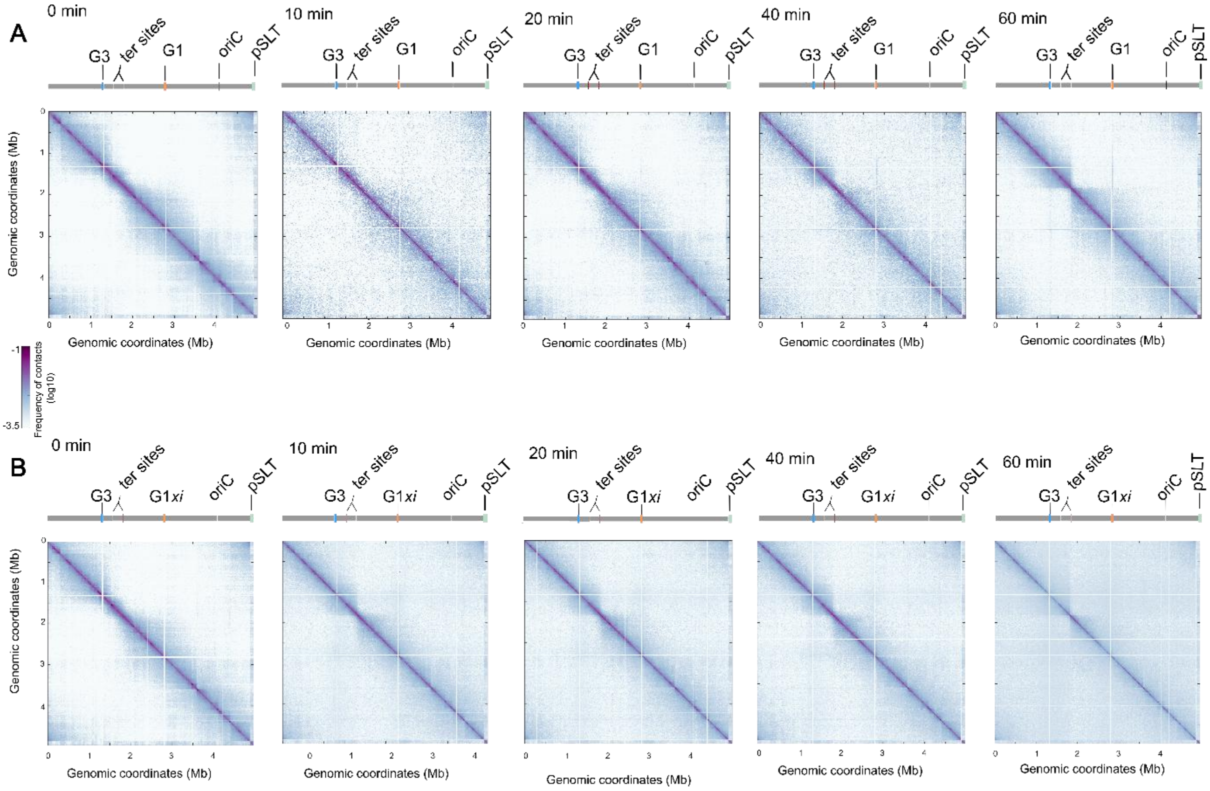


**Supplementary Figure 3. Hi-C matrices without HiCBerg rescue.**

A) Hi-C contact maps of the *Salmonella* chromosome for strain Gifsy-$3^+$, Gifsy-$1^+$ at 0, 10, 20, 40, and 60-minutes post-induction. Genomic coordinates (in Mb) are displayed on both axes. The colormap represents contact frequency, with darker purple indicating higher contact frequencies.

B) Hi-C contact maps of the *Salmonella* chromosome for strain Gifsy-$3^+$, Gifsy-*1xis/int* at 0, 10, 20, 40, and 60 minutes post-AntG induction. Genomic coordinates (in Mb) are displayed on both axes. The colormap represents contact frequency, with darker purple indicating higher contact frequencies.

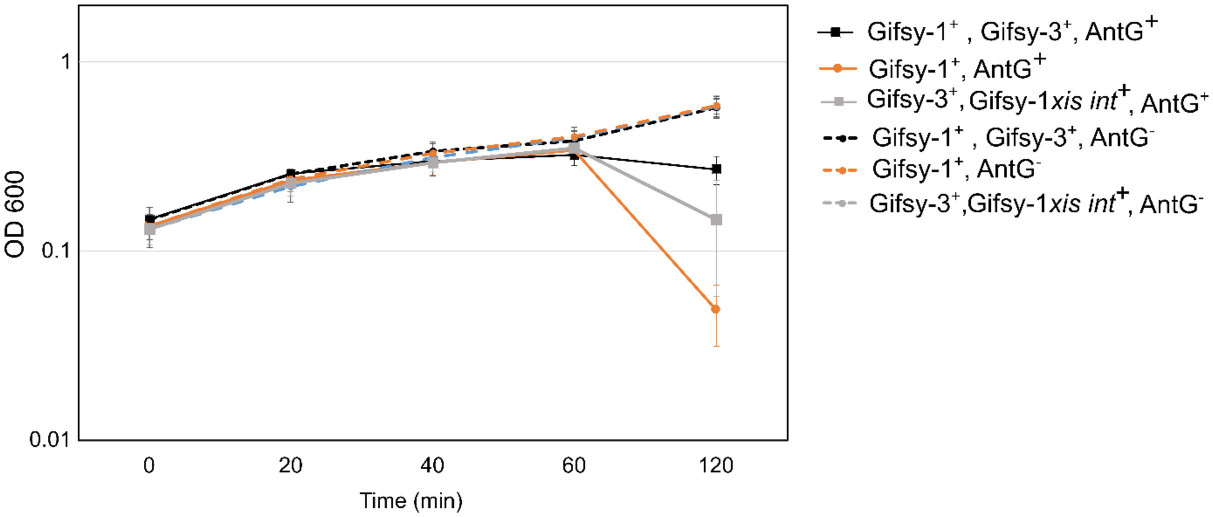


**Supplementary Figure 4. Growth curve of Gifsy-1 *xis/int* mutant during activation.**
Growth curves ($OD_{600}$) of *Salmonella* strains with different prophage configurations, with or without AntG induction. Strains: Gifsy-1+ & Gifsy-3+ (black), Gifsy-1+ (orange), Gifsy-1xis int+ (gray). Solid lines represent conditions in which AntG was induced, while dashed lines represent conditions in which AntG was not induced. Error bars indicate standard deviation of three independent replicates.

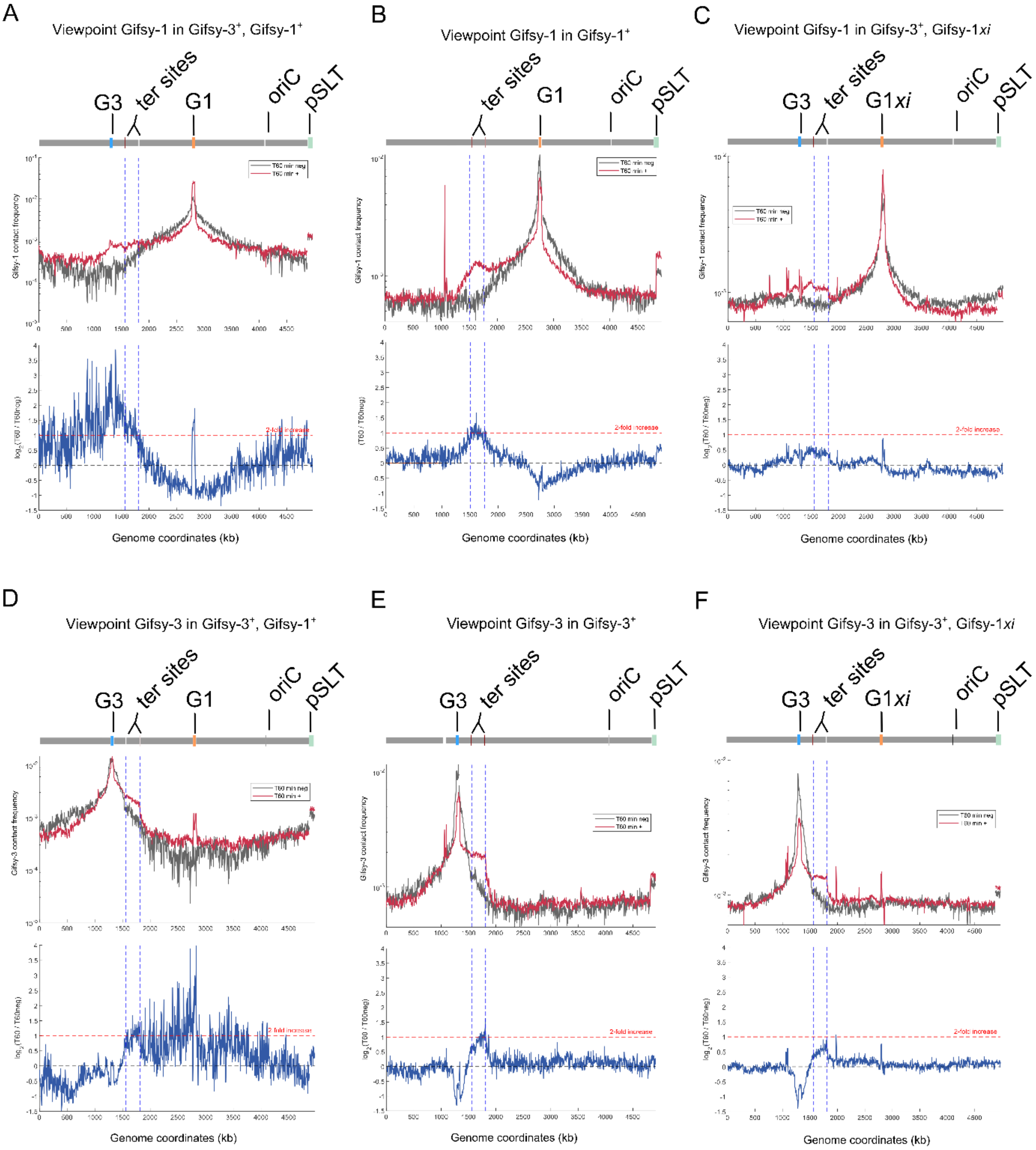


**Supplementary Figure 5. Gifsy 4C profiles along the genome in different genetic backgrounds.** Profiles are shown for Gifsy-1 as the viewpoint in **(A)** WT, **(B)** Gifsy-1+, and **(C)** the Gifsy-3+, Gifsy-1 *xis/int* mutant; and for Gifsy-3 in **(D)** WT, **(E)** Gifsy-3+, and **(F)** the Gifsy-3+, Gifsy-1 *xis/int* mutant. The Gifsy viewpoints comprised all 5-kb bins spanning the Gifsy genomic region in the corresponding genome reference. For each genomic bin, contact frequencies were averaged across the Gifsy viewpoint bins to generate the virtual 4C profile. Upper panels show the profiles at 60 min without activation (gray) and after 60 min of activation (red). Lower panels show $\log_2$(T60/T60neg), calculated from the mean contact profiles for bins with positive, finite values at both time points. The horizontal red dashed line indicates a twofold increase in contact frequency ($\log_2$ ratio = 1). Vertical blue dashed lines mark the *ter* sites. Genomic coordinates are shown in kilobases relative to each genome reference. Profiles were derived from merged Hi-C data from two biological replicates.

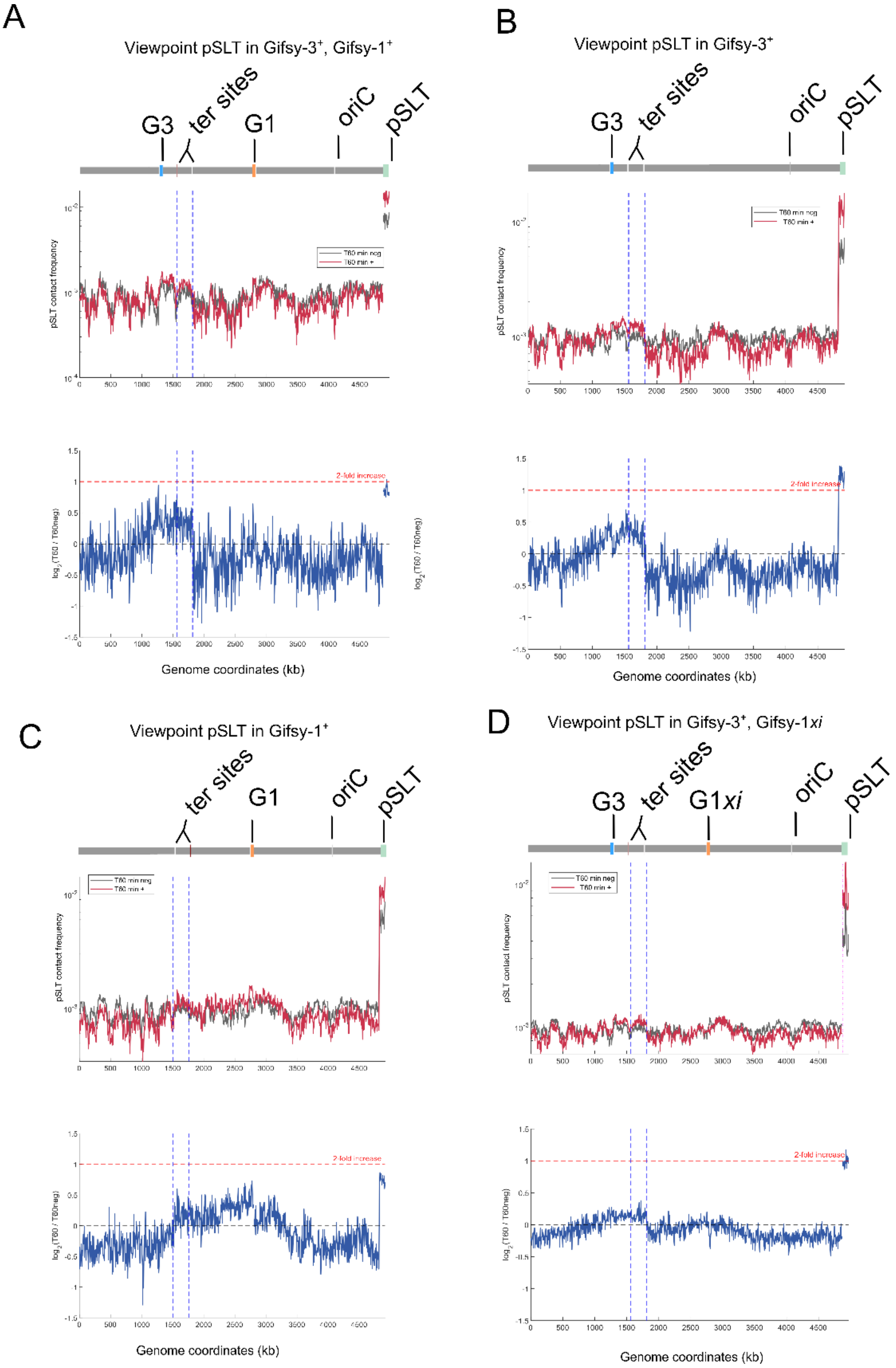


**Supplementary Figure 6. pSLT 4C profiles along the genome in different genetic backgrounds.** Profiles are shown for pSLT as the viewpoint in **(A)** WT, **(B)** Gifsy-3+, **(C)** the Gifsy-1+ and **(D)** Gifsy-3+, Gifsy-1 *xis/int* mutant. pSLT viewpoints comprised all 5-kb bins spanning the plasmid genomic region in the corresponding genome reference. For each genomic bin, contact frequencies were averaged across the plasmid viewpoint bins to generate the virtual 4C profile. Upper panels show the profiles at 60 min without activation (gray) and after 60 min of activation (red). Lower panels show $\log_2$(T60/T60neg), calculated from the mean contact profiles for bins with positive, finite values at both time points. The horizontal red dashed line indicates a twofold increase in contact frequency ($\log_2$ ratio

= 1). Vertical blue dashed lines mark the *ter* sites. Genomic coordinates are shown in kilobases relative to each genome reference. Profiles were derived from merged Hi-C data from two biological replicates.

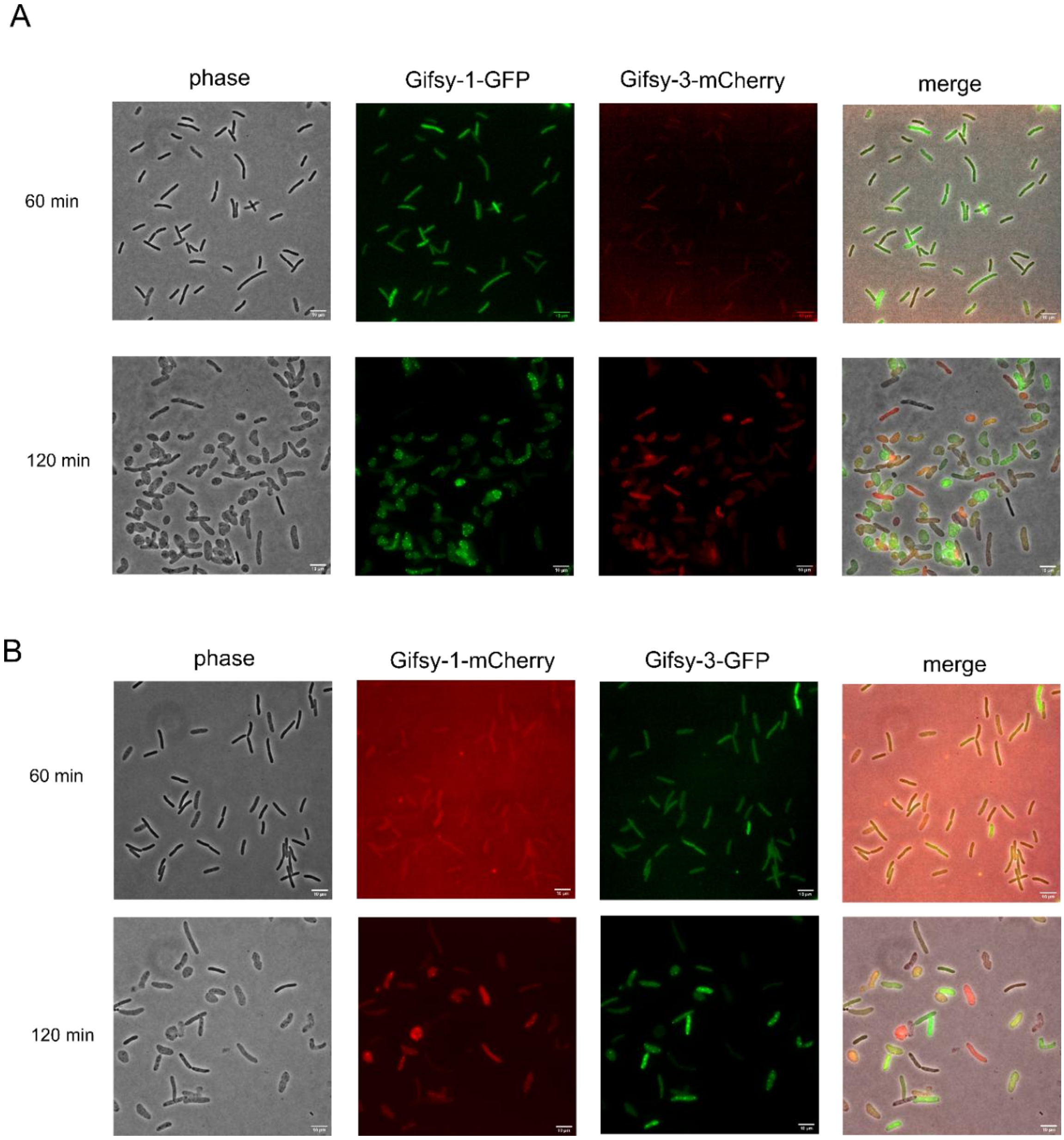


**Supplementary Figure 7**: Examples of *Salmonella* cells quantified by cytometry in Figure 6A (A) and 6B (B).

**Supplementary Table 1. *attP/attB* ratio for Gifsy-1 and Gifsy-3 across the different genetic backgrounds studied.** Reads containing *attP* or *attB* sites from two independent MFA experiments were counted and normalized to the total number of reads, and the resulting *attP/attB* ratio was calculated.

| Time | **Gifsy-3+, Gifsy-1+** | | **Gifsy3+** | **Gifsy1+** | **Gifsy-3, Gifsy-1*xi*** |
| --- | --- | --- | --- | --- | --- |
| | *attP/attB* Gifsy-1 | *attP/attB* Gifsy-3 | *attP/attB* Gifsy-3 | *attP/attB* Gifsy-1 | *attP/attB* Gifsy-3 |
| 0 | 0 | 0 | 0 | 0 | 0 |
| 10 | 0,9 | 0 | 1 | 0,9 | 0 |
| 20 | 0,8 | 1,3 | 2,4 | 2,0 | 2,2 |
| 40 | 3,5 | 3,7 | 2,9 | 13,6 | 3,6 |
| 60 | 4,4 | 6,1 | 4,5 | 32,5 | 5,3 |

**Supplementary Table 2.** List of strains used in this study

| strains | genotype | references |
| --- | --- | --- |
| MA13665 | (*S. Typhimurium* 14028s tetR-Ptet-antG1::frt-kan-frt) pSLT [+] Gifsy-1 [+]<br>Gifsy-3 [+] | This study |
| MA14855 | (*S. Typhimurium* 14028s ΔGifsy-1::tetR-Ptet-antG1) pSLT [+] Gifsy-3 [+] Bossi Lab, this work | This study |
| Ma14856 | (*S. Typhimurium* 14028s ΔGifsy3::tetR-Ptet-antG1) pSLT [+] Gifsy-1 [+] Bossi Lab, this work | This study |
| MA14858 | (*S. Typhimurium* 14028s Gifsy-1Δxis-int::tetR-Ptet-antG1) pSLT [+] Gifsy-1 [+]<br>Gifsy-3 [+] | This study |
| MA14959 | *S. Typhimurium* 14028s Gifsy _tfa-GFP **/ΔG3** | This study |
| MA14963 | *S. Typhimurium* 14028s G3_tfa-GFP **/ΔG1** | This study |
| MA14957 | *S. Typhimurium* 14028s G1_tfa-GFP | G3_tfa-mCherry | This study |
| MA14965 | *S. Typhimurium* 14028s G1_tfa-mCherry | G3_tfa-GFP | This study |

**Supplementary Table 3.** List of Hi-C libraries generated in this study

| ID | Strain | experimental condition | Replicate |
| --- | --- | --- | --- |
| SP11 | MA13665 | Static growth at 37°C, OD 0.1 37°C, time 0 min | 1 |
| SP12 | | Static growth at 37°C, OD 0.1 37°C, time 60 min without prophage activation (-AhTc) | 1 |
| SP13 | | Static growth at 37°C, OD 0.1 37°C, time 10 min after prophage activation (+AhTc) | 1 |
| SP14 | | Static growth at 37°C, OD 0.1 37°C, time 20 min after prophage activation (+AhTc) | 1 |
| SP15 | | Static growth at 37°C, OD 0.1 37°C, time 40 min after prophage activation (+AhTc) | 1 |
| SP16 | | Static growth at 37°C, OD 0.1 37°C, time 60 min after prophage activation (+AhTc) | 1 |
| SP01bis | | Static growth at 37°C, OD 0.1 37°C, time 0 min | 2 |
| SP02 | | Static growth at 37°C, OD 0.1 37°C, time 60 min without prophage activation (-AhTc) | 2 |
| SP03 | | Static growth at 37°C, OD 0.1 37°C, time 60 min after prophage activation (+AhTc) | 2 |
| SP29 | MA14855 | Static growth at 37°C, OD 0.1 37°C, time 0 min | 1 |
| SP30 | | Static growth at 37°C, OD 0.1 37°C, time 60 min without prophage activation (-AhTc) | 1 |
| SP31 | | Static growth at 37°C, OD 0.1 37°C, time 10 min after prophage activation (+AhTc) | 1 |
| SP32 | | Static growth at 37°C, OD 0.1 37°C, time 20 min after prophage activation (+AhTc) | 1 |
| SP33 | | Static growth at 37°C, OD 0.1 37°C, time 40 min after prophage activation (+AhTc) | 1 |
| SP34 | | Static growth at 37°C, OD 0.1 37°C, time 60 min after prophage activation (+AhTc) | 1 |
| SP35 | MA14858 | Static growth at 37°C, OD 0.1 37°C, time 0 min | 1 |
| SP36 | | Static growth at 37°C, OD 0.1 37°C, time 10 min after prophage activation (+AhTc) | 1 |
| SP37 | | Static growth at 37°C, OD 0.1 37°C, time 20 min after prophage activation (+AhTc) | 1 |
| SP38 | | Static growth at 37°C, OD 0.1 37°C, time 40 min after prophage activation (+AhTc) | 1 |
| SP39 | | Static growth at 37°C, OD 0.1 37°C, time 60 min without prophage activation (-AhTc) | 1 |
| SP40 | | Static growth at 37°C, OD 0.1 37°C, time 60 min after prophage activation (+AhTc) | 1 |
| SP41 | MA14856 | Static growth at 37°C, OD 0.1 37°C, time 0 min | 1 |
| SP42 | | Static growth at 37°C, OD 0.1 37°C, time 60 min without prophage activation (-AhTc) | 1 |
| SP43 | | Static growth at 37°C, OD 0.1 37°C, time 10 min after prophage activation (+AhTc) | 1 |
| SP44 | | Static growth at 37°C, OD 0.1 37°C, time 20 min after prophage activation (+AhTc) | 1 |

| | | | |
|---|---|---|---|
| SP45 | | Static growth at 37°C, OD 0.1 37°C, time 40 min after prophage activation (+AhTc) | 1 |
| SP46 | | Static growth at 37°C, OD 0.1 37°C, time 60 min after prophage activation (+AhTc) | 1 |
| SP53 | | Static growth at 37°C, OD 0.1 37°C, time 0 min | 2 |
| SP54 | | Static growth at 37°C, OD 0.1 37°C, time 60 min without prophage activation (-AhTc) | 2 |
| SP55 | | Static growth at 37°C, OD 0.1 37°C, time 10 min after prophage activation (+AhTc) | 2 |
| SP56 | | Static growth at 37°C, OD 0.1 37°C, time 20 min after prophage activation (+AhTc) | 2 |
| SP57 | | Static growth at 37°C, OD 0.1 37°C, time 40 min after prophage activation (+AhTc) | 2 |
| SP58 | | Static growth at 37°C, OD 0.1 37°C, time 60 min after prophage activation (+AhTc) | 2 |
| SP59 | MA14855 | Static growth at 37°C, OD 0.1 37°C, time 0 min | 2 |
| SP60 | | Static growth at 37°C, OD 0.1 37°C, time 60 min without prophage activation (-AhTc) | 2 |
| SP61 | | Static growth at 37°C, OD 0.1 37°C, time 10 min after prophage activation (+AhTc) | 2 |
| SP62 | | Static growth at 37°C, OD 0.1 37°C, time 20 min after prophage activation (+AhTc) | 2 |
| SP63 | | Static growth at 37°C, OD 0.1 37°C, time 40 min after prophage activation (+AhTc) | 2 |
| SP64 | | Static growth at 37°C, OD 0.1 37°C, time 60 min after prophage activation (+AhTc) | 2 |
| SP65 | MA14858 | Static growth at 37°C, OD 0.1 37°C, time 0 min | 2 |
| SP66 | | Static growth at 37°C, OD 0.1 37°C, time 60 min without prophage activation (-AhTc) | 2 |
| SP67 | | Static growth at 37°C, OD 0.1 37°C, time 10 min after prophage activation (+AhTc) | 2 |
| SP68 | | Static growth at 37°C, OD 0.1 37°C, time 20 min after prophage activation (+AhTc) | 2 |
| SP69 | | Static growth at 37°C, OD 0.1 37°C, time 40 min after prophage activation (+AhTc) | 2 |
| SP70 | | Static growth at 37°C, OD 0.1 37°C, time 60 min after prophage activation (+AhTc) | 2 |
| SP11 | MA13665 | Static growth at 37°C, OD 0.1 37°C, time 0 min | 1 |
| SP12 | | Static growth at 37°C, OD 0.1 37°C, time 60 min without prophage activation (-AhTc) | 1 |
| SP13 | | Static growth at 37°C, OD 0.1 37°C, time 10 min after prophage activation (+AhTc) | 1 |
| SP14 | | Static growth at 37°C, OD 0.1 37°C, time 20 min after prophage activation (+AhTc) | 1 |
| SP15 | | Static growth at 37°C, OD 0.1 37°C, time 40 min after prophage activation (+AhTc) | 1 |
| SP16 | | Static growth at 37°C, OD 0.1 37°C, time 60 min after prophage activation (+AhTc) | 1 |
| SP01bis | | Static growth at 37°C, OD 0.1 37°C, time 0 min | 2 |
| SP02 | | Static growth at 37°C, OD 0.1 37°C, time 60 min without prophage activation (-AhTc) | 2 |

| | | | |
|---|---|---|---|
| SP03 | | Static growth at 37°C, OD 0.1 37°C, time 60 min after prophage activation (+AhTc) | 2 |
| SP29 | MA14855 | Static growth at 37°C, OD 0.1 37°C, time 0 min | 1 |
| SP30 | | Static growth at 37°C, OD 0.1 37°C, time 60 min without prophage activation (-AhTc) | 1 |
| SP31 | | Static growth at 37°C, OD 0.1 37°C, time 10 min after prophage activation (+AhTc) | 1 |
| SP32 | | Static growth at 37°C, OD 0.1 37°C, time 20 min after prophage activation (+AhTc) | 1 |
| SP33 | | Static growth at 37°C, OD 0.1 37°C, time 40 min after prophage activation (+AhTc) | 1 |
| SP34 | | Static growth at 37°C, OD 0.1 37°C, time 60 min after prophage activation (+AhTc) | 1 |
| SP35 | MA14858 | Static growth at 37°C, OD 0.1 37°C, time 0 min | 1 |
| SP36 | | Static growth at 37°C, OD 0.1 37°C, time 10 min after prophage activation (+AhTc) | 1 |
| SP37 | | Static growth at 37°C, OD 0.1 37°C, time 20 min after prophage activation (+AhTc) | 1 |
| SP38 | | Static growth at 37°C, OD 0.1 37°C, time 40 min after prophage activation (+AhTc) | 1 |
| SP39 | | Static growth at 37°C, OD 0.1 37°C, time 60 min without prophage activation (-AhTc) | 1 |
| SP40 | | Static growth at 37°C, OD 0.1 37°C, time 60 min after prophage activation (+AhTc) | 1 |
| SP41 | MA14856 | Static growth at 37°C, OD 0.1 37°C, time 0 min | 1 |
| SP42 | | Static growth at 37°C, OD 0.1 37°C, time 60 min without prophage activation (-AhTc) | 1 |
| SP43 | | Static growth at 37°C, OD 0.1 37°C, time 10 min after prophage activation (+AhTc) | 1 |
| SP44 | | Static growth at 37°C, OD 0.1 37°C, time 20 min after prophage activation (+AhTc) | 1 |
| SP45 | | Static growth at 37°C, OD 0.1 37°C, time 40 min after prophage activation (+AhTc) | 1 |
| SP46 | | Static growth at 37°C, OD 0.1 37°C, time 60 min after prophage activation (+AhTc) | 1 |
| SP53 | | Static growth at 37°C, OD 0.1 37°C, time 0 min | 2 |
| SP54 | | Static growth at 37°C, OD 0.1 37°C, time 60 min without prophage activation (-AhTc) | 2 |
| SP55 | | Static growth at 37°C, OD 0.1 37°C, time 10 min after prophage activation (+AhTc) | 2 |
| SP56 | | Static growth at 37°C, OD 0.1 37°C, time 20 min after prophage activation (+AhTc) | 2 |
| SP57 | | Static growth at 37°C, OD 0.1 37°C, time 40 min after prophage activation (+AhTc) | 2 |
| SP58 | | Static growth at 37°C, OD 0.1 37°C, time 60 min after prophage activation (+AhTc) | 2 |
| SP59 | MA14855 | Static growth at 37°C, OD 0.1 37°C, time 0 min | 2 |
| SP60 | | Static growth at 37°C, OD 0.1 37°C, time 60 min without prophage activation (-AhTc) | 2 |
| SP61 | | Static growth at 37°C, OD 0.1 37°C, time 10 min after prophage activation (+AhTc) | 2 |

| | | | |
| --- | --- | --- | --- |
| SP62 | | Static growth at 37°C, OD 0.1 37°C, time 20 min after prophage activation (+AhTc) | 2 |
| SP63 | | Static growth at 37°C, OD 0.1 37°C, time 40 min after prophage activation (+AhTc) | 2 |
| SP64 | | Static growth at 37°C, OD 0.1 37°C, time 60 min after prophage activation (+AhTc) | 2 |
| SP65 | MA14858 | Static growth at 37°C, OD 0.1 37°C, time 0 min | 2 |
| SP66 | | Static growth at 37°C, OD 0.1 37°C, time 60 min without prophage activation (-AhTc) | 2 |
| SP67 | | Static growth at 37°C, OD 0.1 37°C, time 10 min after prophage activation (+AhTc) | 2 |
| SP68 | | Static growth at 37°C, OD 0.1 37°C, time 20 min after prophage activation (+AhTc) | 2 |
| SP69 | | Static growth at 37°C, OD 0.1 37°C, time 40 min after prophage activation (+AhTc) | 2 |
| SP70 | | Static growth at 37°C, OD 0.1 37°C, time 60 min after prophage activation (+AhTc) | 2 |

**Supplementary Table 4.** List of MFA libraries generated in this study

| ID | Strain | experimental condition | Replicate |
| --- | --- | --- | --- |
| SP47 | MA13665 | Static growth at 37°C, OD 0.1 37°C, time 0 min | 1 |
| SP48 | | Static growth at 37°C, OD 0.1 37°C, time 60 min without prophage activation (-AhTc) | 1 |
| SP49 | | Static growth at 37°C, OD 0.1 37°C, time 10 min after prophage activation (+AhTc) | 1 |
| SP50 | | Static growth at 37°C, OD 0.1 37°C, time 20 min after prophage activation (+AhTc) | 1 |
| SP51 | | Static growth at 37°C, OD 0.1 37°C, time 40 min after prophage activation (+AhTc) | 1 |
| SP52 | | Static growth at 37°C, OD 0.1 37°C, time 60 min after prophage activation (+AhTc) | 1 |
| SP71 | | Static growth at 37°C, OD 0.1 37°C, time 0 min | 2 |
| SP72 | | Static growth at 37°C, OD 0.1 37°C, time 60 min without prophage activation (-AhTc) | 2 |
| SP73 | | Static growth at 37°C, OD 0.1 37°C, time 10 min after prophage activation (+AhTc) | 2 |
| SP74 | | Static growth at 37°C, OD 0.1 37°C, time 20 min after prophage activation (+AhTc) | 2 |
| SP75 | | Static growth at 37°C, OD 0.1 37°C, time 40 min after prophage activation (+AhTc) | 2 |
| SP76 | | Static growth at 37°C, OD 0.1 37°C, time 60 min after prophage activation (+AhTc) | 2 |
| SP77 | MA14855 | Static growth at 37°C, OD 0.1 37°C, time 0 min | 1 |
| SP79 | | Static growth at 37°C, OD 0.1 37°C, time 10 min after prophage activation (+AhTc) | 1 |
| SP80 | | Static growth at 37°C, OD 0.1 37°C, time 20 min after prophage activation (+AhTc) | 1 |
| SP81 | | Static growth at 37°C, OD 0.1 37°C, time 40 min after prophage activation (+AhTc) | 1 |
| SP82 | | Static growth at 37°C, OD 0.1 37°C, time 60 min after prophage activation (+AhTc) | 1 |
| SP83 | MA14856 | Static growth at 37°C, OD 0.1 37°C, time 0 min | 1 |
| SP84 | | Static growth at 37°C, OD 0.1 37°C, time 60 min without prophage activation (-AhTc) | 1 |
| SP85 | | Static growth at 37°C, OD 0.1 37°C, time 10 min after prophage activation (+AhTc) | 1 |
| SP86 | | Static growth at 37°C, OD 0.1 37°C, time 20 min after prophage activation (+AhTc) | 1 |
| SP87 | | Static growth at 37°C, OD 0.1 37°C, time 40 min after prophage activation (+AhTc) | 1 |
| SP88 | | Static growth at 37°C, OD 0.1 37°C, time 60 min after prophage activation (+AhTc) | 1 |
| SP89 | MA14858 | Static growth at 37°C, OD 0.1 37°C, time 0 min | 1 |
| SP90 | | Static growth at 37°C, OD 0.1 37°C, time 60 min without prophage activation (-AhTc) | 1 |
| SP91 | | Static growth at 37°C, OD 0.1 37°C, time 10 min after prophage activation (+AhTc) | 1 |

| | | | |
|---|---|---|---|
| SP92 | | Static growth at 37°C, OD 0.1 37°C, time 20 min after prophage activation (+AhTc) | 1 |
| SP93 | | Static growth at 37°C, OD 0.1 37°C, time 40 min after prophage activation (+AhTc) | 1 |
| SP94 | | Static growth at 37°C, OD 0.1 37°C, time 60 min after prophage activation (+AhTc) | 1 |
| SP95 | MA14855 | Static growth at 37°C, OD 0.1 37°C, time 0 min | 2 |
| SP96 | | Static growth at 37°C, OD 0.1 37°C, time 60 min without prophage activation (-AhTc) | 2 |
| SP97 | | Static growth at 37°C, OD 0.1 37°C, time 10 min after prophage activation (+AhTc) | 2 |
| SP98 | | Static growth at 37°C, OD 0.1 37°C, time 20 min after prophage activation (+AhTc) | 2 |
| SP99 | | Static growth at 37°C, OD 0.1 37°C, time 40 min after prophage activation (+AhTc) | 2 |
| SP100 | | Static growth at 37°C, OD 0.1 37°C, time 60 min after prophage activation (+AhTc) | 2 |
| SP101 | MA14856 | Static growth at 37°C, OD 0.1 37°C, time 0 min | 2 |
| SP102 | | Static growth at 37°C, OD 0.1 37°C, time 60 min without prophage activation (-AhTc) | 2 |
| SP103 | | Static growth at 37°C, OD 0.1 37°C, time 10 min after prophage activation (+AhTc) | 2 |
| SP104 | | Static growth at 37°C, OD 0.1 37°C, time 20 min after prophage activation (+AhTc) | 2 |
| SP105 | | Static growth at 37°C, OD 0.1 37°C, time 40 min after prophage activation (+AhTc) | 2 |
| SP106 | | Static growth at 37°C, OD 0.1 37°C, time 60 min after prophage activation (+AhTc) | 2 |
| SP107 | MA14858 | Static growth at 37°C, OD 0.1 37°C, time 0 min | 2 |
| SP108 | | Static growth at 37°C, OD 0.1 37°C, time 60 min without prophage activation (-AhTc) | 2 |
| SP109 | | Static growth at 37°C, OD 0.1 37°C, time 10 min after prophage activation (+AhTc) | 2 |
| SP110 | | Static growth at 37°C, OD 0.1 37°C, time 20 min after prophage activation (+AhTc) | 2 |
| SP111 | | Static growth at 37°C, OD 0.1 37°C, time 40 min after prophage activation (+AhTc) | 2 |
| SP112 | | Static growth at 37°C, OD 0.1 37°C, time 60 min after prophage activation (+AhTc) | 2 |
